# BATF3 and BCL6 are associated with CD8+ T cell hyporesponsiveness in chronic infection and cancer

**DOI:** 10.64898/2026.12.11.773221

**Authors:** Anna K. Traunbauer, Shaown Bhattacharyya, Alessandra Soares-Schanoski, Joanna Baginska, Michael P. Manos, David Liu, F. Stephen Hodi, Georg M. Lauer, Santosha Vardhana, Bruce Walker, Gaurav D. Gaiha

**Affiliations:** Ragon Institute of Mass General Brigham, MIT, and Harvard, Cambridge, MA, USA; Department of Biology, Massachusetts Institute of Technology, Cambridge, MA, USA; Dana-Farber Cancer Institute, Boston, MA, United States; Center for Immuno-Oncology, Dana-Farber Cancer Institute, Boston, MA; Department of Medical Oncology, Dana-Farber Cancer Institute, Boston, Massachusetts; Department of Medicine, Brigham and Women’s Hospital, Boston, Massachusetts; Harvard Medical School, Boston, Massachusetts; Department of Medical Oncology, Dana-Farber Cancer Institute, Boston, MA 02115, United States; Melanoma Disease Center, Dana-Farber Cancer Institute, Boston, MA 02115, United States; Harvard Medical School, Boston, MA 02115, United States; Division of Gastroenterology, Massachusetts General Hospital and Harvard Medical School, Boston, MA, USA; Department of Medicine, Lymphoma Service, Memorial Sloan Kettering Cancer Center, New York, NY; Weill Cornell Medical College, New York, NY, USA; Human Oncology and Pathogenesis Program, Memorial Sloan Kettering Cancer Center, New York, NY; Howard Hughes Medical Institute, Chevy Chase, MD, USA; Institute for Medical Engineering and Science, Massachusetts Institute of Technology, Cambridge, MA, USA; Program in Health Sciences and Technology, Harvard Medical School, Massachusetts Institute of Technology, Cambridge, MA, USA

**Keywords:** T Cells, Cytotoxic, AIDS, Cancer, Cell Differentiation

## Abstract

Persistent antigen exposure in chronic viral infections and cancer drives CD8^+^ T cells toward dysfunction. Although transcriptional regulators of exhaustion are well-defined in mouse models, human-specific regulators remain less clear. Here, using an *in vitro* chronic stimulation model with integrated RNA-seq and ATAC-seq, we show that BATF3 and BCL6 are candidate transcriptional regulators associated with human CD8^+^ T cell dysfunction. Both factors showed elevated expression and chromatin accessibility under persistent stimulation, while footprinting and ChIP-seq supported candidate BATF3 occupancy at exhaustion-associated loci. Overexpression of BATF3 or BCL6 in primary human CD8^+^ T cells increased TIM-3 and TCF-1 expression and decreased cytokine production upon mitogenic stimulation. *Ex vivo* analyses of antigen-specific CD8^+^ T cells from individuals with advanced melanoma, HCV, and HIV identified populations with high BATF3 and BCL6 expression exhibiting dysfunction-associated features. BATF3^high^ T cells were also enriched in individuals with progressive HIV disease relative to spontaneous immune control. Single-cell RNA-seq of HIV-specific CD8^+^ T cells identified a candidate BATF3-associated IRF4/NAB1/EGR1 transcriptional program linked to chronic HIV progression. Collectively, our findings identify BATF3 and BCL6 as candidate context-dependent regulators of human CD8^+^ T cell differentiation and hyporesponsiveness, with distinct associations with progenitor- and exhaustion-associated programs.

## INTRODUCTION

CD8^+^ T cells are key components of the cellular immune response that undergo extensive molecular differentiation into effector T cells (T_eff_) upon acute antigen exposure^1^. In contrast, chronic antigen exposure, which occurs during persistent viral infections or in tumors, drives a distinct differentiation trajectory towards T cell exhaustion (T_ex_). Exhausted CD8^+^ T cells are characterized by a hierarchy of functional defects^2,3^, which include sustained expression of inhibitory receptors (e.g. PD-1, TIM-3, CD39)^4^, reduced effector cytokine production^3^, diminished proliferative capacity^5^ and impaired survival^6,7^. These functional changes coincide with a rewiring of transcription factor (TF) networks^8,9^, with epigenetic profiling of T_ex_ cells revealing roughly 6000 open chromatin regions that distinguish them from both T_eff_ and memory T cells (T_mem_)^10–13^ – a degree of epigenetic remodeling on par with differences between major hemopoietic lineages^12^. Collectively, these findings underscore the importance of TF-mediated regulation in establishing T cell exhaustion and dysfunction phenotypes.

While considerable insights have been gained in defining these transcription factor networks, they have largely emerged from studies of murine models. This is in part due to the low frequency of exhausted antigen-specific CD8^+^ T cells that can be obtained *ex vivo* from humans, substantially limiting the ability to perform in-depth transcriptomic and epigenomic analyses. In addition, species-specific differences in TF circuits, activation markers, and exhaustion kinetics restrict the direct applicability of these findings to human disease^3,14,15^. For instance, activated human CD8^+^ T cells upregulate surface HLA-DR, in contrast to mouse T cells^16^. Moreover, T cell exhaustion kinetics vary considerably. For example, in chronic LCMV infection (clone 13) or murine tumor models, a T cell exhaustion endpoint can be achieved in one month, whereas in chronic human infections or cancer, exhaustion only emerges after months to years of heterogenous antigenic conditions leading to the asynchronous generation of heterogeneous populations with exhaustion-associated features^17^. Likewise, thymocyte selection-associated HMG box (TOX) – widely recognized as a master regulator of T_ex_ formation in mice^18–20^ – is expressed in both exhausted CD8^+^ T cells and polyfunctional memory subsets during human HIV infection, highlighting distinct species-specific roles^21^. These differences illustrate the need for dedicated models of human CD8^+^ T cell dysfunction.

To address this issue, we utilized an *in vitro* model that leverages repeated anti-CD3 stimulation of *ex vivo* human CD8^+^ T cells from healthy donors to recapitulate key features of T cell exhaustion. Importantly, this approach facilitated the generation of large numbers of T cells with exhaustion-like features, which enabled comprehensive RNA-seq and ATAC-seq profiling to define key transcriptional regulators. In this system, our model detected well-established exhaustion-associated TFs – including NR4A family members, MYB, RUNX2, ZBED2, NFAT, and IRF family members^22–29^. Consequently, we used this approach to identify two TFs in chronically stimulated CD8^+^ T cells: Basic Leucine Zipper ATF-like Transcription Factor 3 (BATF3), primarily known for its role in conventional type 1 dendritic cells (cDC1)^30^, and B cell lymphoma 6 (BCL6), a transcriptional repressor involved in T follicular helper cell differentiation ^31^.

Both TFs have also been associated with T cell memory formation^32–35^, with a recent CRISPR screen of human CD8^+^ T cells demonstrating that BATF3 may promote specific memory features^36^. However, their roles in human T cell dysfunction remain incompletely defined. In our studies, BATF3 and BCL6 displayed significantly increased expression and chromatin accessibility in persistently stimulated CD8^+^ T cells. Footprinting and ChIP-seq analyses revealed candidate BATF3 occupancy at dysfunction-related enhancers, including *HAVCR2* (which encodes TIM-3), while ectopic overexpression of either BCL6 or BATF3 in primary human CD8^+^ T cells was sufficient to induce sufficient to alter differentiation-associated markers and reduce effector cytokine production. We further validated these findings *in vivo* by profiling chronically stimulated antigen-specific CD8^+^ T cells from individuals with advanced melanoma (tumor stage III/IV), untreated Hepatitis C virus (HCV) infection and people living with HIV (PLWH). Across cohorts, we identified BCL6^high^BATF3^high^ T cell subsets with dysfunction-associated phenotypes. Notably, within the HCV cohort, direct-acting antiviral therapy for HCV led to marked reductions in BCL6 and BATF3 expression for HCV-specific CD8^+^ T cells, while similarly in our HIV cohort, high BATF3 expression was most pronounced in untreated HIV progressors. Single-cell RNA-seq (scRNA-seq) of HIV-specific CD8^+^ T cells further identified a candidate BATF3-associated IRF4/NAB1/EGR1 program^37–40^ linked to dysfunction-associated transcriptional programs. Together, these findings support BATF3 and BCL6 as candidate, context-dependent regulators associated with a hyporesponsive human CD8^+^ T cell state across chronic viral infections and cancer.

## RESULTS

### Chronic stimulation of human CD8^+^ T cells is associated with upregulation of BATF3 and BCL6

To identify regulators of human CD8^+^ T cell dysfunction, we utilized an *in vitro* system that mimics persistent antigenic stimulation of primary CD8^+^ T cells derived from healthy human donors. After two days of an initial activation with anti-CD3 and anti-CD28 antibodies to model TCR stimulation and co-stimulation, CD8^+^ T cells were expanded under either single additional anti-CD3 stimulation (“acute”) or repeated anti-CD3 re-stimulation every two days for 14 days (“chronic”; Fig. 1A). Notably, CD8^+^ T cells stimulated under these *in vitro* “chronic” conditions exhibited features associated with T cell exhaustion, which include elevated inhibitory receptor expression (e.g. PD-1, TIM-3, CD39) (Fig. 1B), diminished production of cytokines (TNF-α, IFN-γ) (Fig. 1B), impaired proliferation (Fig. 1C) and reduced viability (Fig. S1).

**Figure 1.**
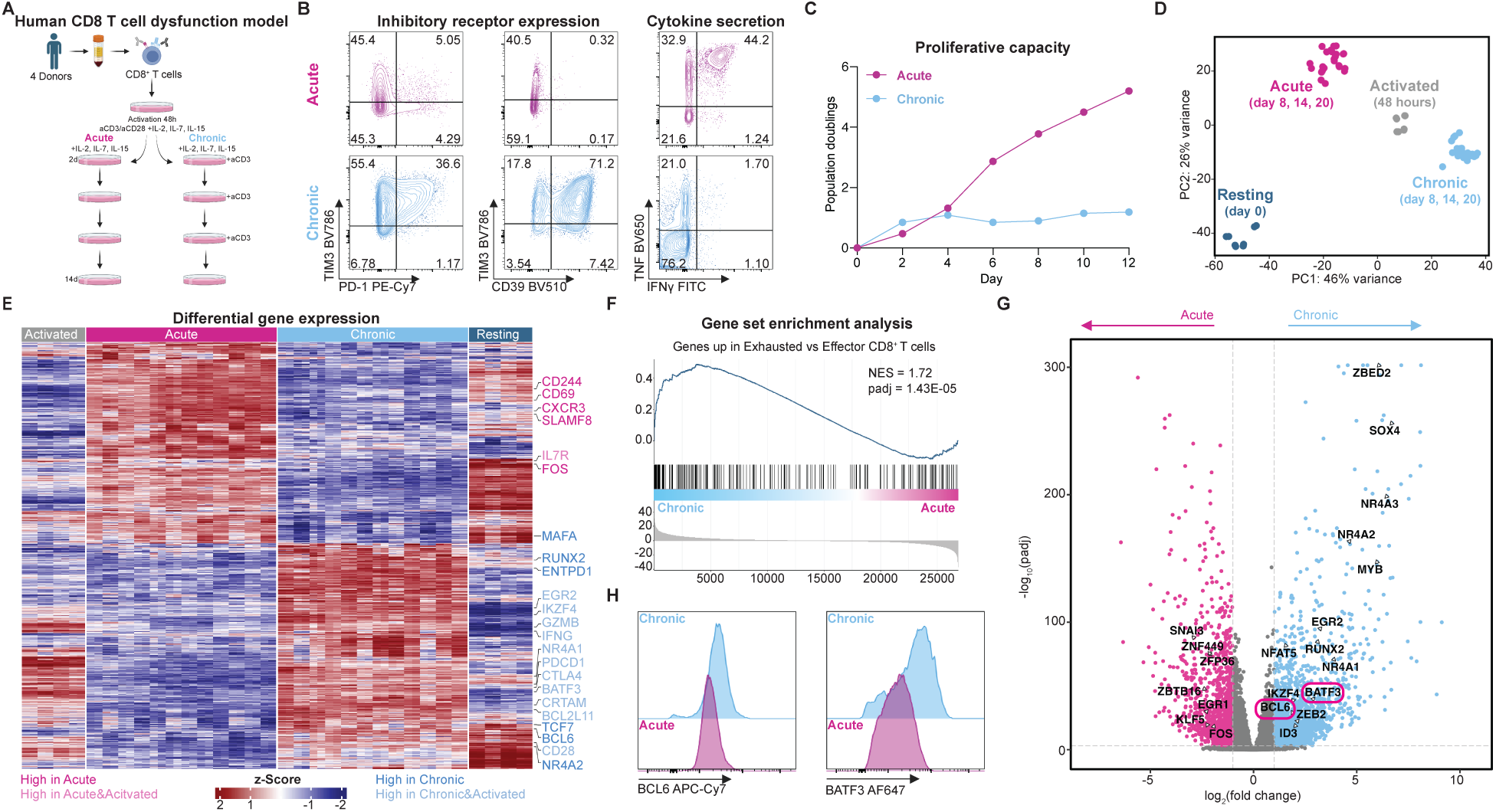
Chronic stimulation of human CD8^+^ T cells leads to upregulation of BATF3 and BCL6. (**A**) Graphical overview of the *in vitro* chronic stimulation model of human CD8^+^ T cell dysfunction. (**B**) Representative inhibitory receptor expression and cytokine production by acutely and chronically stimulated CD8^+^ T cells upon restimulation with PMA and ionomycin 14 days after activation. (**C**) Population doublings of acutely and chronically stimulated CD8^+^ T cells 14 days after initial stimulation. (**D**) Principal component analysis of bulk RNA-seq of resting (unstimulated), activated (48 hours), acutely (8, 14, and 20 days) and chronically stimulated (8, 14, and 20 days) CD8^+^ T cells (healthy donors (biological replicates), n=4, technical replicates n=2). (**E**) Heatmap and hierarchical clustering of differentially expressed genes (DEGs) in resting (unstimulated), activated (48 hours), acutely (8, 14, and 20 days) and chronically stimulated (8, 14, and 20 days) CD8^+^ T cells (healthy donors (biological replicates), n=4, technical replicates n=2). DEGs were calculated with DESeq2 and DEGs of interest are highlighted. Color bars depict normalized z-scores for each DEG. (**F**) Gene set enrichment plot showing that chronically stimulated CD8^+^ T cells are significantly enriched for genes expressed in exhausted gp33-specific CD8^+^ T cells (GSE9650). (**G**) Volcano plot of selected differentially expressed transcription factors in acutely (8, 14, and 20 days) and chronically (8, 14, and 20 days) stimulated CD8^+^ T cells (healthy donors (biological replicates), n=4, technical replicates n=2), Benjamini-Hochberg-adjusted P ≤ 0.001 with absolute(log_2_(fold change) > 1) calculated with DESeq2. Transcription factors of interest are highlighted. (**H**) BCL6 and BATF3 protein expression in acutely and chronically stimulated CD8^+^ T cells 14 days post activation by flow cytometry.

We next sought to identify the transcription factors (TFs) that underlie these exhaustion-like changes. To delineate the underlying transcriptional programs, we performed bulk RNA sequencing (RNA-seq) of unstimulated (resting), activated (48 hours), acute (restimulated once with anti-CD3 and harvested at 8, 14 and 20 days) and chronic (restimulated repeatedly with anti-CD3 every 2 days and harvested at 8, 14, and 20 days) CD8^+^ T cells from four healthy donors (Fig. S2). Principal component analysis (PCA) revealed four distinct clusters with minimal within-group variance (Fig. 1D). Day 14 was selected for the integrated transcriptomic and epigenomic analyses as an intermediate time point at which chronically stimulated CD8^+^ T cells exhibited pronounced exhaustion-associated phenotypic and functional changes. Differential gene expression analysis at day 14 showed that acute stimulation expectedly led to upregulation of activation genes (*CD244, CD69, FOS*)^41–43^, while chronically stimulated cells exhibited higher expression of exhaustion-associated genes (*ENTPD1, NR4A2, RUNX2*)^24,44,45^ and immediate-early TCR-response genes (*PDCD1, CTLA4*, and *NR4A1*)^23,34^ (Fig.1E). We next performed gene set enrichment analyses (GSEA) comparing human *in vitro* differentially expressed genes (DEGs; chronic vs acute) with murine DEGs from acute (Armstrong) versus chronic (clone 13) Lymphocytic Choriomeningitis Virus (LCMV) infection, with the latter leading to persistent infection and T cell exhaustion^15^. Interestingly, we observed significant transcriptional overlap, with *in vitro* chronically stimulated human CD8^+^ T cells sharing a core exhaustion signature with LCMV clone 13-derived gp33-specific CD8^+^ T cells (Fig. 1F). Both acute- and chronic-stimulated human cells upregulated *TOX*, a TF essential for murine T_ex_ formation, but not exclusively tied to human exhaustion^18–21^. In contrast, *TCF7* (encoding TCF-1)^46^ was higher in chronically stimulated CD8^+^ T cells compared to acutely stimulated counterparts (Fig. 1E, Fig. S3), consistent with retention of a memory-associated transcriptional program under chronic stimulation^33^.

Bulk RNA-seq revealed differential expression of several well-established TFs implicated in T cell exhaustion – *NR4A1, EGR2, ZBED2, MYB,* and *NFAT5* ^22,24–28^ under chronic stimulation (Fig. 1E and G, Fig. S3), supporting the relevance of the *in vitro* model system. Notably, we also detected sustained *BATF3* expression and preservation of *BCL6* expression in chronically stimulated CD8^+^ T cells compared with acute stimulation conditions (Fig. 1E and G, Fig. S3). Both factors have been previously associated with T cell memory formation^32–36^, but not classically with T cell exhaustion. Basic Leucine Zipper ATF-like Transcription Factor 3 (BATF3) is primarily known for its role in conventional type 1 dendritic cells (cDC1)^30^, while B cell Lymphoma 6 (BCL6) is a transcriptional repressor central to T follicular helper cell differentiation^31^. Although the related transcription factor BATF has been implicated in T cell exhaustion^47,48^, *BATF* was induced upon activation similarly to *BATF3*; however *BATF3* showed preferential enrichment in chronically stimulated cells relative to acute stimulation (Fig. S3). In addition, BATF3 and BCL6 protein levels increased in CD8^+^ T cells following repeated anti-CD3 stimulation *in vitro* (Fig. 1H), suggesting a potential role for these transcription factors in chronic stimulation-associated CD8^+^ T cell differentiation and dysfunction in humans.

### Multi-omics integration reveals increased *BATF3* and *BCL6* chromatin accessibility and motif occupancy in chronically stimulated human CD8^+^ T cells

Given the upregulation of BATF3 and BCL6 mRNA and protein expression in chronically stimulated CD8^+^ T cells, we next asked whether their loci also become epigenetically primed, supporting potential regulatory involvement. ATAC-seq analysis of acutely stimulated CD8^+^ T cells at day 14 revealed that accessible regions were enriched at loci associated with effector function, proliferation and cell-cycle regulation, such as *TBX21, MKI67* and *TOP1*^49–52^. In contrast, chronically stimulated cells exhibited increased accessibility at genes linked to T cell anergy and exhaustion, including *NR4A1, HAVCR2, EOMES* and multiple *NFAT* family members^5,22,24,53,54^ (Fig. 2A). Notably, the *BATF*3 and *BCL6* loci were also significantly more open in chronically stimulated CD8^+^ T cells (Fig. 2A, C). For *BCL6,* several peaks of enhanced accessibility appeared upstream of its transcriptional start site (TSS) – a region corresponding to a well-characterized enhancer in B cells^55^ (Fig. 2B). Similarly, the *BATF3* locus acquired a discrete accessibility peak under chronic stimulation conditions (Fig. 2A and C).

**Figure 2.**
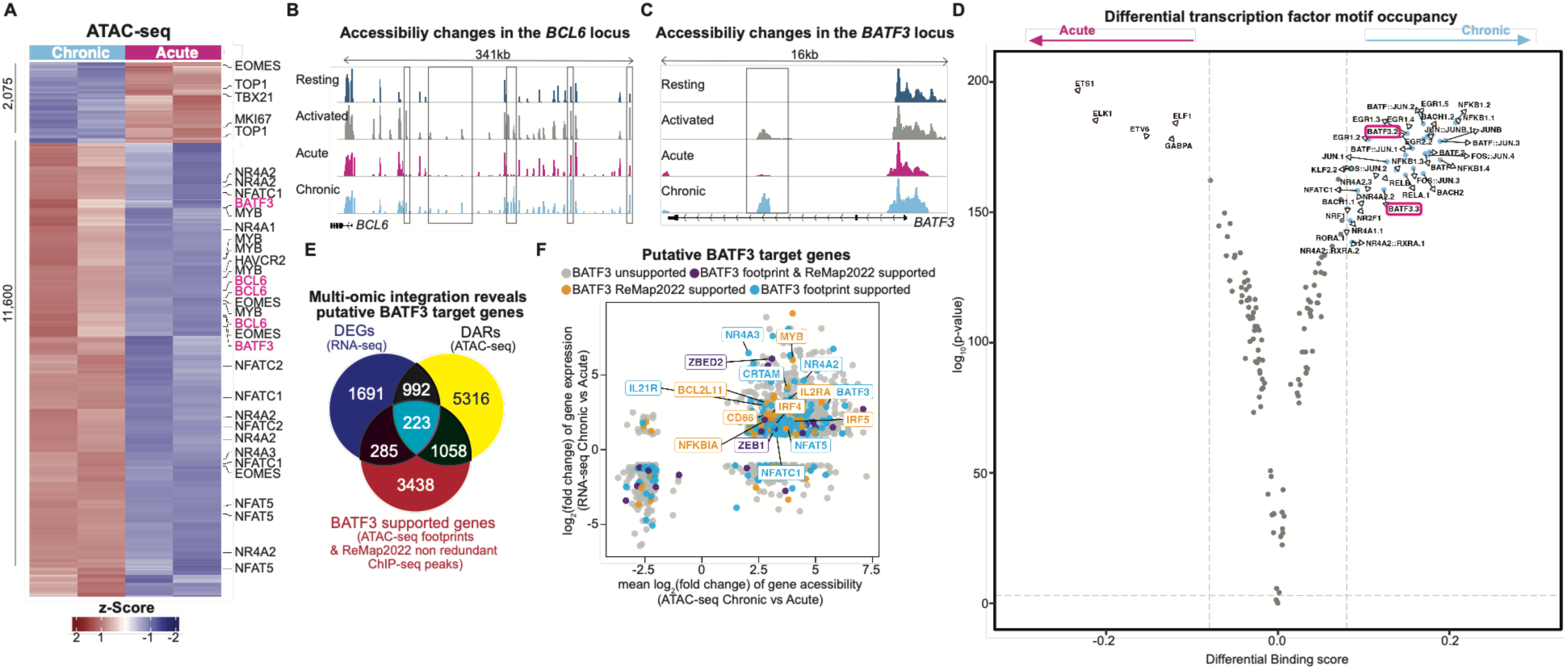
Multi-omics integration reveals increased BATF3 and BCL6 chromatin accessibility, motif occupancy and candidate associated genes in in chronically stimulated human CD8^+^ T cells. **(A)** Heatmap with hierarchical clustering of differentially accessible genes in acutely and chronically stimulated CD8^+^ T cells. 14 days after activation (n=2) calculated with DESeq2 (Benjamini-Hochberg-adjusted P < 0.05 with absolute (log_2_(fold change) > 2). Differentially accessible genes of interest are highlighted. Color bars show normalized z-scores for each differentially accessible gene. **(B)** Chromatin accessibility tracks for the *BCL6* locus in resting, activated, acutely and day 14 chronically stimulated CD8^+^ T cells. **(C)** Chromatin accessibility tracks for the *BATF3* locus in resting, activated, acutely and day 14 chronically stimulated CD8^+^ T cells. **(D)** Volcano plot of differentially bound motifs in acutely and day 14 chronically stimulated CD8^+^ T cells calculated by TOBIAS using BINDetect (*P* value ≤ 0.001, absolute(differential binding score) > 0.15). **(E)** Integration of significantly differentially expressed gene (DEGs) list (bulk RNA-seq Chronic vs Acute, Benjamini-Hochberg-adjusted P < 0.05, absolute (log2(fold change) > 1) with significantly differentially accessible chromatin regions (DARs) (ATAC-seq Chronic vs Acute, Benjamini-Hochberg-adjusted P < 0.05) and with footprints at BATF3-associated motifs (inferred occupancy at BATF3-associated motifs in Chronic in proximity of TSS) and genes bound by BATF3 according to public ChIP-seq data (GSE94732, GSE97661) to identify 223 candidate BATF3-associated genes. **(F)** Scatterplot of log_2_(fold change) in gene expression (RNA-seq DEGs Chronic vs Acute, Benjamini-Hochberg-adjusted P < 0.05, absolute (log_2_(fold change) > 1) vs mean log_2_(fold change) in gene accessibility (ATAC-seq Chronic vs Acute, Benjamini-Hochberg-adjusted P < 0.05) BATF3 unsupported (grey), BATF3-associated motif footprint supported (blue), BATF3 ReMap2022 supported (ChIP-seq, orange) and BATF3-associated motif footprint and ReMap2022 supported (purple). The total BATF3 supported genes were n=223.

Since open chromatin often corresponds to active TF binding, we next examined inferred occupancy at BATF3-associated motifs within these accessible regions to determine whether they may contribute to regulatory programs associated with dysfunction. TF footprinting of chronically stimulated cells revealed significantly increased occupancy at BATF3 motifs – at a level comparable with footprints of other established exhaustion-associated TFs (NFAT, NR4A, BATF, AP-1 and EGR families)^22,24,26,27,29,47,56,57^ (Fig. 2D). In contrast, ETS family motifs (i.e. GABPa, ETV6, ETS and ELF1), which correlate with cytolytic function and memory formation^29,58^, were enriched in acutely stimulated cells (Fig. 2D).

To define candidate BATF3-associated genes, we next performed a three-way integration of (1) DEGs from RNA-seq (chronic vs acute stimulation), (2) differentially accessible regions (DARs) from ATAC-seq (chronic vs acute stimulation), and (3) candidate BATF3-associated genes supported by footprints in chronically stimulated cells and published BATF3 ChIP-seq data from the ReMap2022 database (GSE94732 and GSE97661)^59,60^. Specifically, we focused on binding sites supported by these datasets to increase confidence in predicted regulatory interactions. While these datasets were generated from human transformed cell lines rather than primary CD8⁺ T cells, they provide complementary evidence supporting BATF3 occupancy at candidate regulatory regions. This analysis identified 223 genes with concordant expression, accessibility, motif-footprinting, and public ChIP-seq support (Fig. 2E). Importantly, among these candidate BATF3-associated genes were multiple TFs previously implicated in CD8^+^ T cell dysfunction – NR4A family members^22–24^, NFAT family members^56^, *MYB*^25^, *ZBED2*^28,61^ and *IRF4*^61^ – all of which were upregulated and more accessible in chronically stimulated cells (Fig. 2F). BCL6 motif and public ChIP-seq analyses did not yield a robust, context-appropriate target set that could be interpreted with confidence in primary human CD8^+^ T cells.

To determine whether the BATF3-associated regulatory program identified in our *in vitro* chronic stimulation model was conserved *in vivo*, we analyzed a published single-cell ATAC-seq dataset of human tumor-infiltrating CD8⁺ T cells (TILs)^62^. Consistent with established differentiation trajectories, memory associated regulators including *TCF7, LEF1,* and *BACH2*^63^ displayed the highest gene and motif activity in naïve and memory populations, whereas established regulators associated with chronic antigenic stimulation, including BATF and NR4A family^22,24,47^, were enriched in terminal T_ex_ cells (Fig. S4A, B). Within this framework, *BATF3* gene activity was selectively enriched in terminally exhausted cells (Fig. S4A), while BATF3 motif activity likewise peaked within terminally exhausted populations (Fig. S4B). In contrast, *BCL6* gene activity and BCL6 motif activity were enriched in early T_ex_ cells relative to intermediate and terminal Tex populations (Fig. S4A, B), consistent with its established association with progenitor- and memory-associated T cell programs^33,35,55^.

Together, these data demonstrate that chronic antigenic stimulation of human CD8^+^ T cells enhances chromatin accessibility at *BATF3* and *BCL6* loci, which is associated with their elevated expression. In addition, enrichment of occupancy at BATF3-associated motifs, coupled with parallel increases in accessibility at exhaustion-regulator loci, further supports a role for BATF3 in transcriptional programs associated with CD8^+^ T cell dysfunction.

### Ectopic overexpression of BATF3 and BCL6 induces features of T cell dysfunction

Having identified BATF3 and BCL6 by transcriptional and epigenetic analyses, we next evaluated whether overexpression of these TFs was sufficient to induce exhaustion-associated features. We transduced primary human CD8^+^ T cells from nine healthy donors with lentiviruses encoding BATF3 or BCL6 (or eGFP control; Fig. S5A, B). BATF3 and BCL6 overexpression (OE) led to significant upregulation of the inhibitory receptor TIM-3 (Fig. S6A, B) and increased frequency of TIM-3^+^ CD8^+^ T cells (Fig. 3A, B). This combination of markers is not typically observed in canonical T_pex_ cells, which are generally TIM-3⁻, indicating that enforced expression of BATF3 or BCL6 can engage noncanonical combinations of differentiation-associated features. Notably, BATF3 OE produced a larger TIM-3 induction than BCL6 OE, suggesting a greater effect by BATF3 on TIM-3 expression (Fig. 3B, Fig. S6B). Consistent with these overexpression data, ATAC-seq data from *in vitro* chronically stimulated cells revealed enhanced chromatin accessibility at the *HAVCR2* locus (encoding TIM-3) compared to acutely stimulated cells (Fig. 2A, Fig. 3C). In chronically stimulated cells, footprints at BATF3-associated motifs appeared in accessible regions and immediately upstream of the *HAVCR2* TSS. Public BATF3 ChIP-seq data (GSE97661)^59,60^ identified another binding site ∼7kb upstream of the TSS, which was accessible under chronic stimulation conditions (Fig. 3C). Collectively, these data support candidate BATF3 occupancy at regulatory regions near *HAVCR2* and are consistent with BATF3-associated regulation of TIM-3 expression under chronic stimulation.

**Figure 3.**
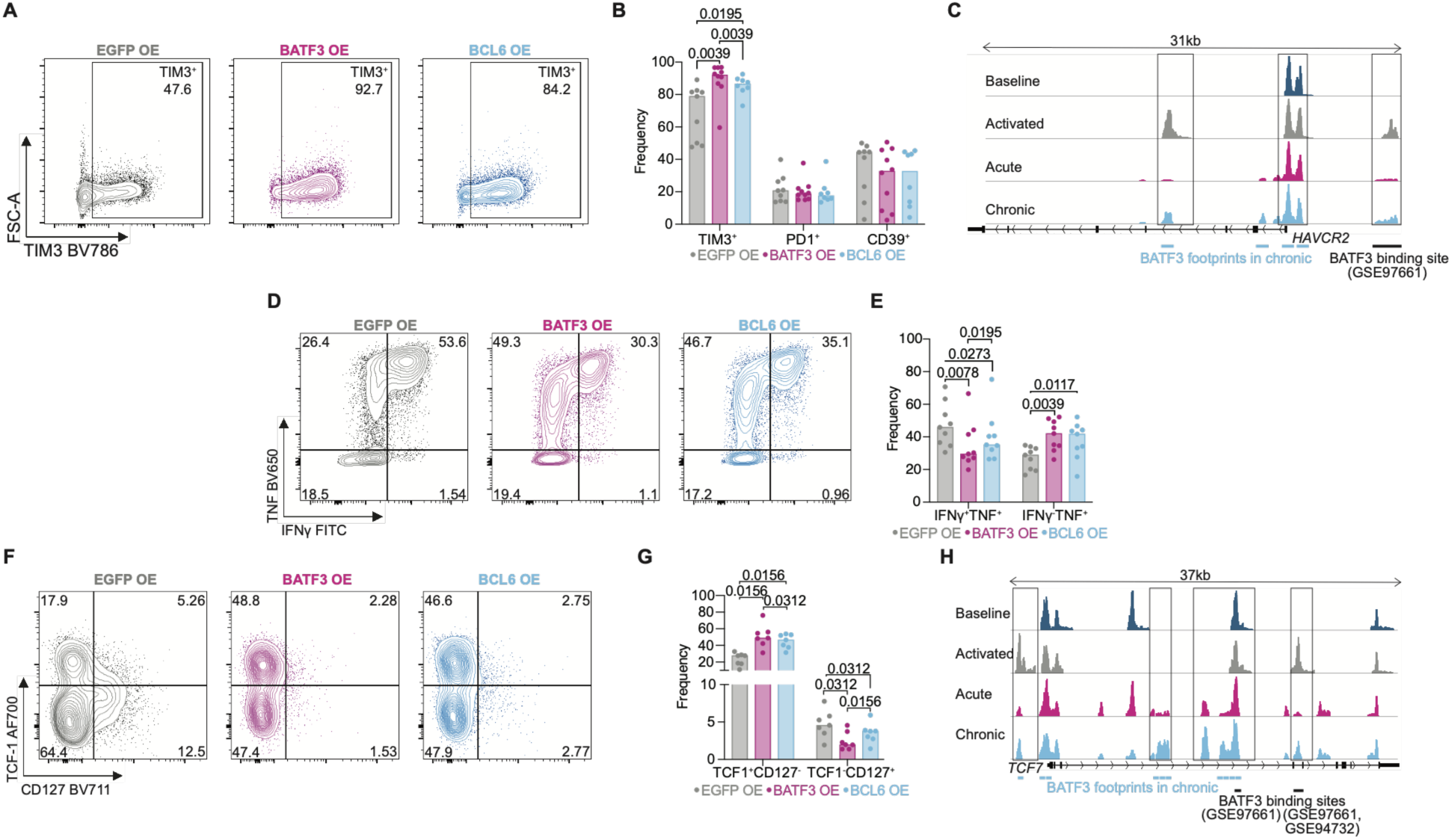
BATF3 and BCL6 induce exhaustion-associated features. (**A**) Representative frequency of TIM-3^+^ CD8+ T cells overexpressing eGFP, BATF3, or BCL6 7 days post-transduction. (**B**) Frequency of TIM-3^+^, PD-1^+^ or CD39^+^ CD8+ T cells overexpressing eGFP, BATF3, or BCL6 7 days post-transduction. (**C**) Chromatin accessibility tracks for the *HAVCR2* locus in resting, activated, acutely and chronically stimulated CD8^+^ T cells with footprints at BATF3-associated motifs from ATAC-seq and BATF3 binding site from public ChIP-seq (GSE97661). (**D**) Representative TNFα and IFNγ production upon PMA and ionomycin restimulation of eGFP, BATF3 and BCL6 overexpressing (OE) CD8^+^ T cells from human donors 7 days post-transduction. (**E**) Frequency of IFN-γ^+^TNF-α^+^ and IFN-γ^−^TNF-α^+^ CD8^+^ T cells following PMA and ionomycin restimulation from human donors 7 days post-transduction (n=9). (**F**) Representative TCF-1 and CD127 expression in eGFP, BATF3 and BCL6 overexpressing (OE) CD8^+^ T cells from human donors 7 days post-transduction. (**G**) Frequency of TCF-1^+^CD127^−^ and TCF-1^+^CD127^+^ human CD8^+^ T cells upon eGFP, BATF3 and BCL6 overexpression 7 days post-transduction (n=7). (**H**) Chromatin accessibility tracks for the TCF7 locus in resting, activated, acutely and chronically stimulated CD8^+^ T cells with footprints at BATF3-associated motifs from ATAC-seq and BATF3 binding sites from public ChIP-seq (GSE97661, GSE94732). *P* values were calculated with Wilcoxon matched-pairs signed-rank test.

To investigate the impact of BATF3 and BCL6 overexpression on T cell function, we evaluated cytokine production in BATF3 and BCL6 OE CD8^+^ T cells following stimulation with PMA and ionomycin. This revealed that overexpression of either TF exhibited a significant reduction in IFN-γ⁺TNF-α⁺ dual-expressing cells in comparison to eGFP controls, indicating loss of polyfunctionality (Fig. 3D, E). Interestingly, despite the reduction in cytokine output, OE of either TF increased the proportions of TCF-1^+^ CD8^+^ T cells (Fig. S6C, D), consistent with our earlier observation that chronic antigen exposure *in vitro* also leads to higher TCF-1 levels (Fig. 1E, Fig. S3, Fig. S7A). Further phenotyping revealed that TCF-1 upregulation occurred predominantly within the CD127 negative (CD127^−^) subset and in addition, BATF3 or BCL6 overexpression led to an expansion of TCF-1^+^CD127^−^ cells and a concurrent decrease in TCF-1^+^CD127^+^ cells (Fig. 3F, G). Moreover, total CD127 expression fell in both OE groups (Fig. S6E, F). Importantly, the induction of TCF-1 by either TF was primarily restricted to TOX^+^ cells, resulting in a higher frequency of TCF-1^+^TOX^+^ CD8^+^ T cells (Fig. S6G, H). While these features are compatible with progenitor-exhausted states (Tpex), the concurrent induction of TIM-3 indicates a noncanonical combination of progenitor- and exhaustion-associated features^64^. Concordantly, ATAC-seq analyses of chronically stimulated cells showed increased accessibility at the TCF7 locus (encoding TCF-1; Fig. 3H). Several footprints at BATF3-associated motifs were detected in accessible regions in the chronic condition or corresponded to BATF3 binding sites according to public ChIP-seq data (GSE94732 and GSE97661). Together, these findings suggest that both TFs can induce exhaustion-associated features – TIM-3 upregulation, diminished effector function and memory marker remodeling – in response to persistent antigen exposure.

### Elevated BATF3 and BCL6 expression characterizes melanoma- and HCV-specific CD8^+^ T cells exhibiting exhaustion-associated features

To determine whether these *in vitro* findings were also observed *in vivo*, we evaluated the expression of BATF3 and BCL6 in human disease-associated antigen-specific CD8^+^ T cells. We first examined melanoma, where tumor burden provides persistent antigen stimulation, by analyzing peripheral blood mononuclear cells (PBMCs) from nine HLA-A*02^+^ individuals with advanced (Stage III/IV) disease prior to checkpoint inhibitor blockade (Table 1). Using pooled HLA-A*02 class I multimers specific for melanoma antigens MART1, gp100 and NY-ESO, we identified melanoma-specific CD8^+^ T cells for nine individuals and compared them to autologous CMV- and EBV-specific populations, which experience only episodic antigen stimulation (Fig. 4A). Flow cytometry revealed that melanoma-specific CD8^+^ T cells were enriched for cells with high BCL6 and PD-1 expression (BCL6^high^PD1^+^), whereas CMV- and EBV-specific cells predominantly exhibited low BCL6 expression (BCL6^low^PD1^+^) (Fig. 4B, C). Within the melanoma-specific BCL6^high^PD1^+^ subset, BATF3 expression was also elevated compared to the BCL6^low^PD1^+^ fraction (Fig. 4D, E), consistent with an association between dual expression of BCL6 and BATF3 and persistent antigenic exposure.

**Figure 4.**
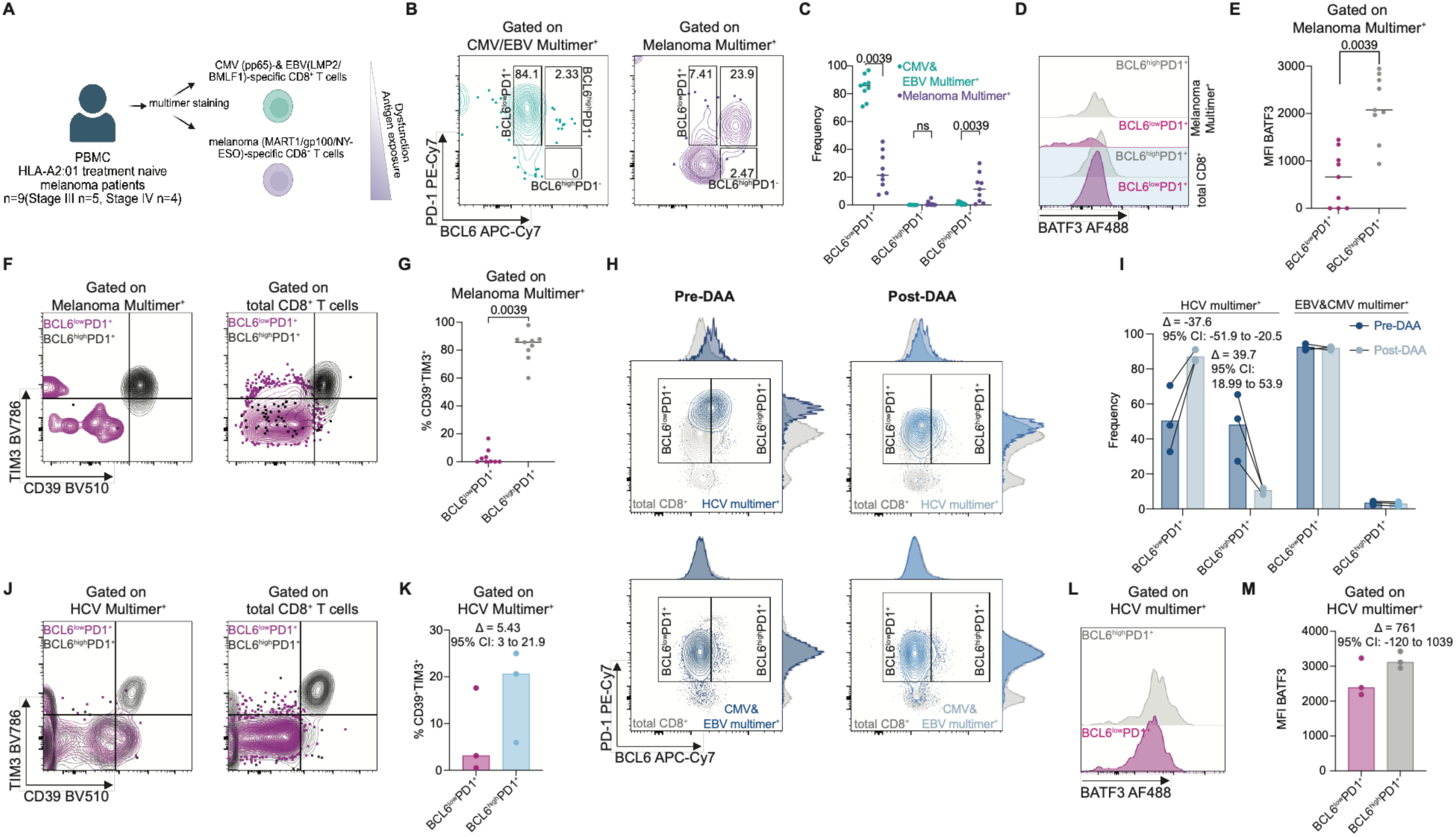
Elevated expression of BATF3 and BCL6 in melanoma-specific and HCV-specific CD8^+^ T cells. (**A**) Graphical overview of the melanoma-patient cohort and experimental design of flow cytometry profiling approach of CMV/EBV-specific and melanoma-specific CD8^+^ T cells in a study cohort of HLA-A2:01 persons living with melanoma (n=9). (**B**) Representative gating of BCL6^low^PD1^+^, BCL6^high^PD1^−^ and BCL6^high^PD1^+^ CMV/EBV or melanoma multimer^+^ CD8^+^ T cell populations. (**C**) Frequency of BCL6^low^PD1^+^, BCL6^high^PD1^−^ and BCL6^high^PD1^+^ among CMV/EBV or melanoma multimer^+^ CD8^+^ T cells in peripheral blood of melanoma patients (n=9). (**D**) Representative BATF3 expression in total and melanoma-specific BCL6^low^PD1^+^ and BCL6^high^PD1^+^ CD8^+^ T cells. (**E**) Median fluorescence intensity (MFI) of BATF3 expression in melanoma multimer^+^ BCL6^low^PD1^+^ and BCL6^high^PD1^+^ CD8^+^ T cell populations (n=9). (**F**) Representative gating of CD39^+^TIM-3^+^ cells in melanoma multimer^+^ and total BCL6^low^PD1^+^ and BCL6^high^PD1^+^ CD8^+^ T cell populations. (**G**) Frequency of CD39^+^TIM-3^+^ cells in melanoma multimer^+^ BCL6^low^PD1^+^ and BCL6^high^PD1^+^ CD8^+^ T cell populations (n=9). (**H**) Representative gating of non-escaped HCV-specific and CMV/EBV-specific BCL6^low^PD1^+^ and BCL6^high^PD1^+^ CD8^+^ T cells pre- and post DAA treatment. (**I**) Frequency of non-escaped HCV multimer^+^ and CMV/EBV-multimer^+^ BCL6^low^PD1^+^ and BCL6^high^PD1^+^ CD8^+^ T cells pre- and post-DAA therapy (n=3). (**J**) Representative gating of CD39^+^TIM-3^+^ cells in non-escaped HCV-multimer^+^ and total BCL6^low^PD1^+^ and BCL6^high^PD1^+^ CD8^+^ T cell populations. (**K**) Frequency of CD39^+^TIM-3^+^ cells in non-escaped HCV-multimer^+^ BCL6^low^PD1^+^ and BCL6^high^PD1^+^ CD8^+^ T cell populations (n=3). (**L**) Representative BATF3 expression in non-escaped HCV-specific BCL6^low^PD1^+^ and BCL6^high^PD1^+^ CD8^+^ T cells. (**M**) Median fluorescence intensity (MFI) of BATF3 expression in non-escaped HCV-multimer^+^ BCL6^low^PD1^+^ and BCL6^high^PD1^+^ CD8^+^ T cell populations (n=3). *P* values were calculated with the Wilcoxon matched-pairs signed-rank test.

**Table 1.** Characteristics of melanoma patient cohort.

| Characteristic | n=11<br>(n=9 with detectable response) | % |
|---|---|---|
| **Gender** |  |  |
| Female | 3 | 27 |
| Male | 8 | 73 |
| **Age range (years)** |  |  |
| 30-50 | 2 | 18 |
| 51-71 | 4 | 36 |
| 72-92 | 5 | 46 |
| **Melanoma Stage** |  |  |
| III | 6 | 55 |
| IV | 5 | 45 |

Assessment of exhaustion-associated markers within melanoma-specific BCL6^high^PD1^+^ CD8^+^ T cells revealed elevated co-expression of CD39 and TIM-3 at levels significantly higher than their BCL6^low^ counterparts (Fig. 4F, G). This subset also exhibited increased TCF-1 expression (Fig. S8A, B), stable TOX expression (Fig. S8C, D) and decreased CD127 expression (Fig. S8E, F), consistent with the findings from our *in vitro* chronic stimulation (Fig. 1E, Fig. S3, Fig. S7A, B) and BATF3/BCL6 overexpression results (Fig. S6C, D). Collectively, these findings suggest that *ex vivo* BCL6^high^BATF3^high^PD1^+^ melanoma-specific CD8^+^ T cells exhibit phenotypic features resembling those observed in our *in vitro* chronic stimulation model and further support the physiological relevance of these TFs under sustained tumor antigen exposure.

To determine whether these findings extend beyond cancer, we evaluated antigen-specific CD8^+^ T cells from chronic Hepatitis C virus (HCV) infection, which is similarly characterized by persistent antigen stimulation but with immunopathology distinct from melanoma. We analyzed longitudinal PBMCs from HLA-A*02⁺ individuals with chronic HCV infection^9^, before (viremic) and after direct-acting antiviral (DAA) therapy (aviremic), which offers an “antigen-on” vs “antigen-off” comparison due to the complete clearance of HCV^65^ (Fig. S9). As with melanoma, viremic (pre-DAA) HCV-specific CD8^+^ T cells were enriched for a BCL6^high^PD1⁺ subset, whereas autologous CMV- and EBV-specific CD8^+^ T cells were primarily BCL6^low^PD1⁺ (Fig. 4H, I). BCL6^high^PD1⁺ HCV-specific CD8⁺ T cells from viremic individuals co-expressed CD39 and TIM-3 (Fig. 4J, K) and exhibited higher levels of BATF3 than BCL6^low^PD1⁺ cells (Fig. 4L, M). After DAA-mediated HCV clearance, the frequency of BCL6^high^PD1⁺ HCV-specific CD8^+^ T cells declined sharply (Fig. 4H, I), while the frequencies of CMV- and EBV-specific BCL6 and PD-1 subsets remained unchanged. These results suggest that persistent antigen exposure, which occurs in untreated HCV infection, is associated with high levels of BCL6 and BATF3 expression CD8^+^ T cells in exhibiting exhaustion-associated features.

### BATF3 and BCL6 define distinct CD8^+^ T cell subsets in people living with HIV that are associated with CD4 T cell count and viremia

Having identified BCL6- and BATF3-expressing CD8^+^ T cells with exhaustion-associated features in melanoma and HCV, we next evaluated these TFs in chronic HIV infection, a setting characterized by varying levels of antigen exposure (viremic vs aviremic) and peripheral CD4^+^ T cell counts. We therefore analyzed PBMCs from three groups: eight viremic anti-retroviral therapy (ART)-naïve chronic progressors (CPs), the same CPs after initiation of suppressive ART (aviremic, ART-suppressed), and ten elite controllers (ECs) who naturally suppress and maintain undetectable viremia in the absence of ART (Fig. 5A; Table 2).

**Figure 5.**
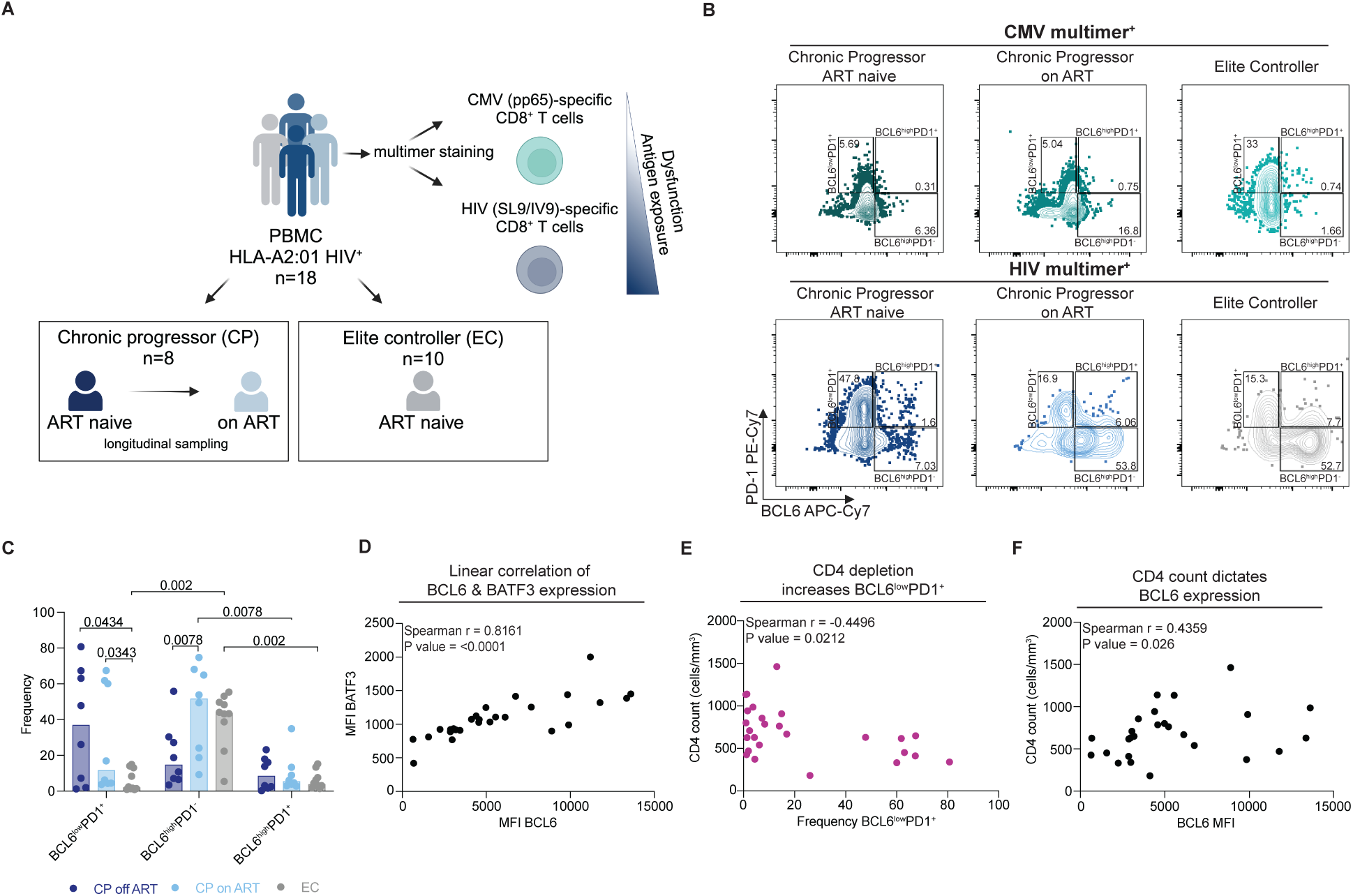
HIV-specific CD8^+^ T cell subsets expressing BATF3 and BCL6 are associated with CD4^+^ T cell count and viremia. (**A**) Graphical overview of PLWH cohort and experimental design of flow cytometry profiling approach of CMV-specific and HIV-specific CD8^+^ T cells in a study cohort of HLA-A*02:01 people living with HIV (n=8) including chronic progressors (CP, n=8) with longitudinal samples from viremic ART naïve and aviremic on ART state as well as aviremic elite controllers (EC, n=10). (**B**) Representative gating of BCL6^low^PD1^+^, BCL6^high^PD1^−^ and BCL6^high^PD1^+^ CMV or HIV multimer^+^ CD8^+^ T cell populations comparing the clinical phenotypes viremic CP ART naïve, aviremic CP on ART and aviremic EC. (**C**) Frequency of HIV-specific BCL6^low^PD1^+^, BCL6^high^PD1^−^ and BCL6^high^PD1^+^ CD8^+^ T cells in CP ART naïve (n=8), CP on ART (n=8) and EC (n=10). (**D**) Spearman correlation of BATF3 and BCL6 MFI in HIV multimer^+^ CD8^+^ T cells (n=24). (**E**) Spearman correlation of CD4 T cell count and frequency of HIV multimer^+^ BCL6^low^PD1^+^ CD8^+^ T cells (n=24). (**F**) Spearman correlation of CD4 T cell count and BCL6 MFI in HIV multimer^+^ CD8^+^ T cells (n=24).

**Table 2.** Characteristics of PLWH cohort.

| Characteristic | EC (n=10) | CP ART naïve (n=8) | CP on ART (n=8) |
|---|---|---|---|
| Female | n=1 | n=0 | n=0 |
| Male | n=9 | n=8 | n=8 |
| Median CD4 count (cells/mm<sup>3</sup>) | 853.5 | 440.5 | 617 |
| Median viral load (copies/ml) | 31.5 | 11949.5 | 35 |
| Median Age at diagnosis (years) | 33.5 | 38.5 | 38.5 |
| Median Age of sampling (years) | 54 | 56 | 49.5 |
| Median time on ART (months) |  |  | 18 |

Immune phenotyping of HIV-specific CD8⁺ T cells from all individuals revealed a dominant population BCL6^low^PD1⁺ subset, which was similar to the profile of CMV-specific cells (Fig. 5B, C), but distinct from what was observed for melanoma and HCV-specific CD8^+^ T cells. However, two additional BCL6/PD-1 subsets emerged within the HIV-specific CD8^+^ T cell population that were BCL6^high^ and expressed PD-1 (BCL6^high^PD1⁺) and BCL6^high^ and lacked PD-1 expression (BCL6^high^PD1^−^) (Fig. 5B, C, Fig. S10A). Interestingly, the BCL6^high^PD1^−^ subset was enriched in aviremic individuals (CPs on ART and ECs), whereas HIV-specific CD8^+^ T cells from viremic CPs (ART-naïve) were predominantly BCL6^low^PD1⁺ (Fig. 5B, C). Nonetheless, we still observed a robust correlation between BCL6 and BATF3 expression in HIV-specific CD8^+^ T cells (Fig. 5D; Spearman R = 0.8161), similar to what was observed in the *in vitro* chronic stimulation model and also *ex vivo* melanoma- and HCV-specific CD8^+^ T cells.

To explore the observed differences in BCL6/PD-1 subset frequencies in HIV-specific CD8^+^ T cells relative to HCV and melanoma, we examined their associations with peripheral CD4 T cell counts and viremia. We therefore correlated the frequency of HIV-specific BCL6^low^PD1⁺ CD8^+^ T cells with clinical CD4 T cell count (Fig. 5E) and observed a significant inverse correlation (Spearman R = −0.4496). Conversely, BCL6 expression in HIV-specific CD8⁺ T cells correlated positively with CD4 T cell count (Fig. 5F) and negatively with viral load (Fig. S10B). The frequency of HIV-specific BCL6^high^PD1^−^ CD8⁺ T cells also trended inversely with viremia (Fig. S10C). Collectively, these findings associate elevated BCL6 expression in HIV-specific CD8^+^ T cells with higher peripheral CD4 T cell counts and lower viremia.The independent contributions of antigen burden, peripheral CD4 T cell counts, and other disease-specific factors cannot be determined from these correlations.

### Elevated BATF3 expression in HIV-specific CD8^+^ T cells is associated with progressive HIV disease

Having identified distinct BCL6/BATF3 subsets within HIV-specific CD8^+^ T cells across aviremic and viremic settings, we next determined how these TFs associate with distinct clinically defined HIV groups. While BCL6^high^ CD8⁺ T cells co-expressed BATF3 in all groups (Fig. 5D), BATF3 expression was significantly higher within the BCL6^high^PD1^−^ subset of both untreated and ART-treated CPs in comparison to ECs (Fig. 6A, B) suggesting that elevated BATF3 levels may distinguish HIV-specific CD8^+^ T cells from CPs in comparison to ECs. A similar, though less pronounced, trend was also observed in the BCL6^high^PD1^+^ population (Fig. 6B).

**Figure 6.**
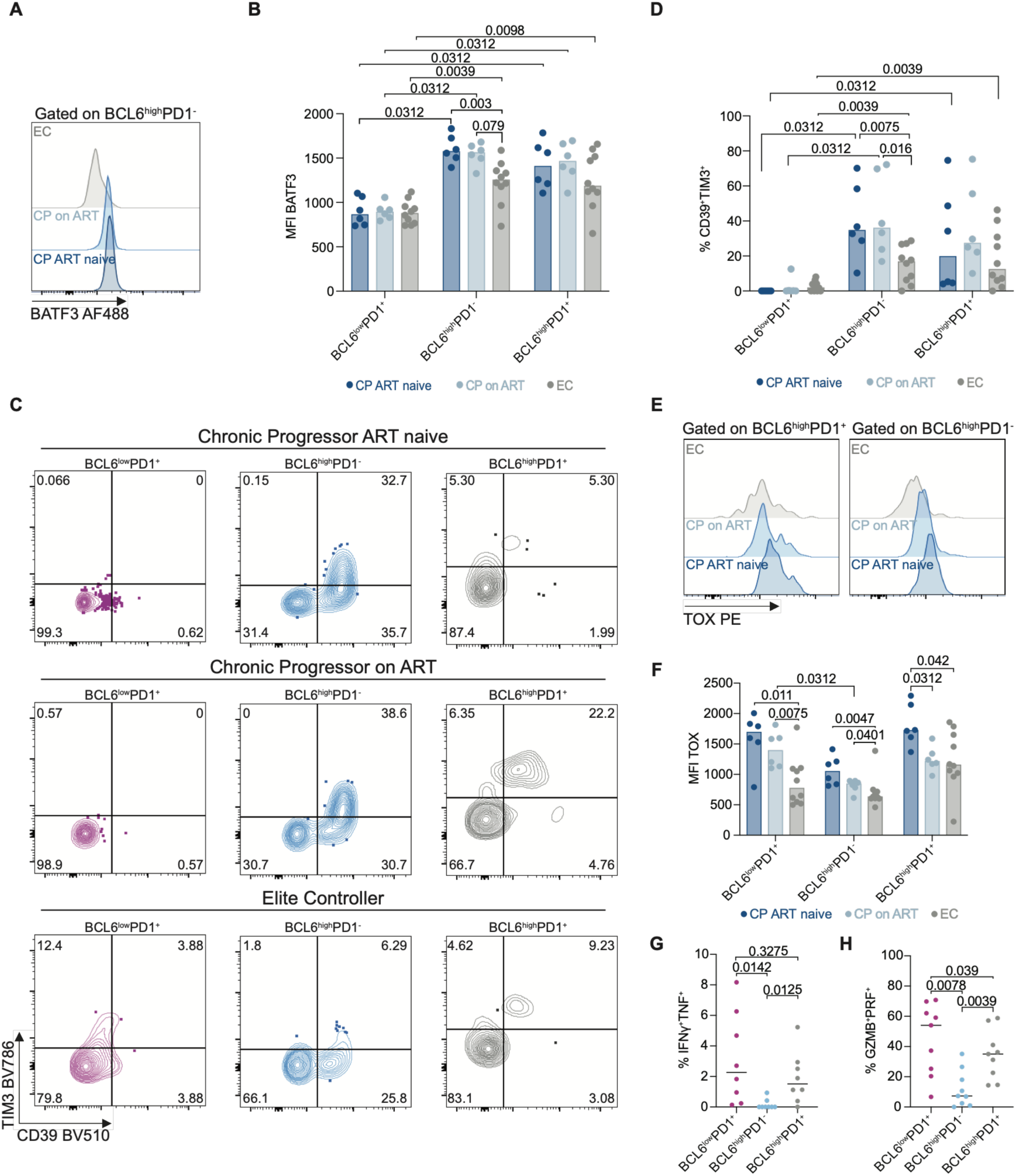
HIV-specific CD8^+^ T cells from chronic progressors exhibit elevated BATF3 expression. (**A**) Representative BATF3 expression in HIV multimer^+^ BCL6^high^PD1^−^ CD8^+^ T cells in a CP ART naïve and on ART individual as well as an EC individual. (**B**) MFI of BATF3 in HIV multimer^+^ BCL6^low^PD1^+^, BCL6^high^PD1^−^ and BCL6^high^PD1^+^ in CP ART naïve (n=6), CP on ART (n=6) and EC (n=10). (**C**) Representative gating of TIM-3 and CD39 in HIV multimer^+^ BCL6^low^PD1^+^, BCL6^high^PD1^−^ and BCL6^high^PD1^+^ CD8^+^ T cells in a CP ART naïve and on ART individual as well as an EC individual. (**D**) Frequency of CD39^+^TIM-3^+^ in HIV multimer^+^ BCL6^low^PD1^+^, BCL6^high^PD1^−^ and BCL6^high^PD1^+^ in CP ART naïve (n=6), CP on ART (n=6) and EC (n=10). (**E**) Representative TOX expression in HIV multimer^+^ BCL6^high^PD1^+^ and BCL6^high^PD1^−^ CD8^+^T cells of an EC, CP ART naïve and on ART. (**F**) TOX MFI in HIV multimer^+^ BCL6^low^PD1^+^, BCL6^high^PD1^−^ and BCL6^high^PD1^+^ in CP ART naïve (n=6), CP on ART (n=6) and EC (n=10). (**G**) Frequency of HIV multimer^+^ IFNγ^+^TNF^+^ in BCL6^low^PD1^+^, BCL6^high^PD1^−^ and BCL6^high^PD1^+^ (n=8) upon HIV multimer stimulation (CP ART naïve n=7, EC n=1). (**H**) Frequency of HIV multimer^+^ GZMB^+^PRF^+^ in BCL6^low^PD1^+^, BCL6^high^PD1^−^ and BCL6^high^PD1^+^ (n=8) upon HIV multimer stimulation (CP ART naïve n=7, EC n=1). (**B-F**) P values for CP ART naïve vs. CP on ART comparisons were calculated with a Wilcoxon matched-pair signed rank test. P values for EC vs. CP ART naïve and EC vs. CP on ART comparisons were calculated with a Mann-Whitney test. (**G-H**) P values were calculated with a Wilcoxon matched-pair signed rank test.

To assess phenotypic and functional differences associated with BATF3 expression, we compared markers across BCL6^high^ subsets and clinical HIV groups. While BCL6^high^ subsets (both PD-1^+^ and PD-1^−^) displayed higher frequencies of cells with dual CD39 and TIM-3 expression relative to BCL6^low^PD1^+^ cells, the frequency of CD39^+^TIM-3^+^ cells in ECs within the BCL6^high^PD1^−^ subset was significantly lower than CPs (Fig. 6C, D). A similar trend was also observed in the BCL6^high^PD1⁺ subset (Fig. 6C, D). Furthermore, TOX expression was uniformly lower in all BCL6 subsets in ECs relative to CPs (Fig. 6E, F). Moreover, BCL6^high^PD1⁺ CD8⁺ T cells from ECs also had higher TCF-1 levels than those from viremic ART-naïve CPs (Fig. S11A, B). In addition, we observed that HIV-specific BCL6^high^ subsets exhibited higher levels of BIM expression (an indicator of apoptosis susceptibility) (Fig. S11C, D), reduced levels of cytokine release upon multimer stimulation (Fig. 6G, Fig. S12A, B) and decreased frequencies of granzyme B (GZMB)^+^ and perforin (PRF)^+^ cells in comparison to BCL6^low^ subsets (Fig. 6H, Fig. S12C, E). Collectively, these data indicate that BCL6^high^ HIV-specific CD8^+^ T cells exhibit reduced effector function, while lower BATF3 expression in BCL6^high^ subsets in ECs is associated with reduced expression of exhaustion-associated markers^66–69^.

### Single cell RNA-seq analysis of BCL6^high^ HIV-specific CD8^+^ T cell subsets in PLWH reveals heterogeneous memory- and exhaustion-associated programs

To further determine the transcriptional programs associated with BCL6 and BATF3-expressing antigen-specific CD8^+^ T cells, we performed single-cell RNA sequencing (scRNA-seq) on sorted HIV-specific and CMV-specific CD8^+^ T cells from 9 HIV^+^ individuals (4 ECs, 5 CPs with longitudinal ART naïve and on ART samples). This unbiased approach allowed us to profile thousands of antigen-specific cells in parallel and enabled high-resolution identification of transcriptionally distinct subpopulations. This revealed 14 distinct clusters of antigen-specific CD8^+^ T cells (Fig. 7A). Two of these clusters were predominantly CMV-specific (one enriched for interferon-stimulated genes and one GZMK^+^ cluster), whereas the remaining 12 clusters comprised HIV-specific CD8^+^ T cells (Fig. S13A). Among HIV-specific cells, ECs were skewed towards an NK-like cluster and a cytotoxic effector cluster, suggesting a more stable and less activated phenotype. In contrast, ART naïve CPs were enriched for activation and stress response clusters, which became markedly contracted following ART initiation (Fig. S13B).

**Figure 7.**
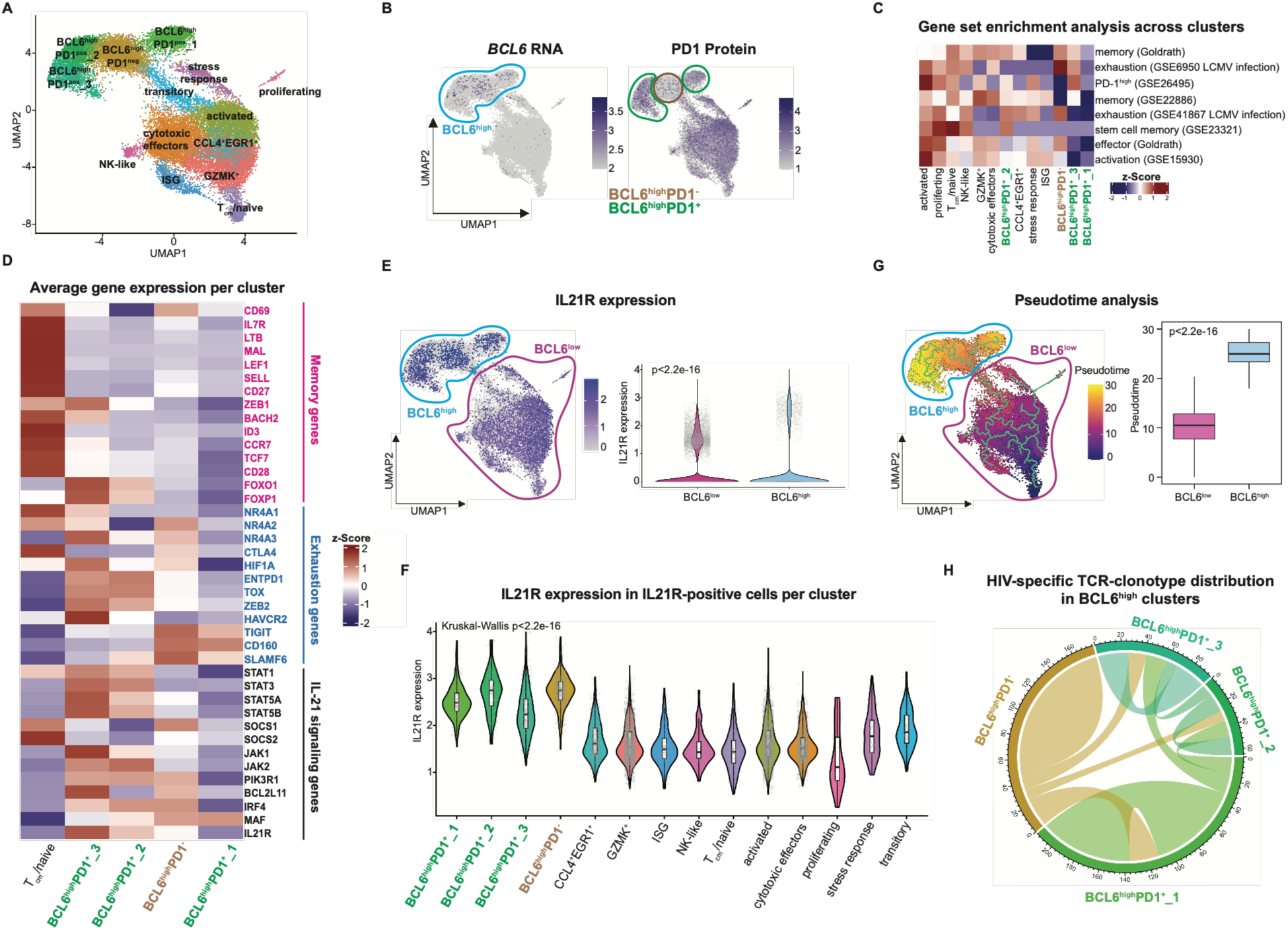
BCL6^high^ HIV-specific CD8^+^ T cell subsets in PLWH exhibit heterogeneous memory- and exhaustion-associated transcriptional programs. **(A)** UMAP from scRNA-seq colored by cluster. **(B)** UMAP from scRNA-seq highlighting clusters that are BCL6^high^PD1^−^ and BCL6^high^PD1^+^. **(C)** Gene set enrichment analysis across clusters showing overlap of cluster with exhaustion, memory, effector and activation gene signatures. **(D)** Heatmap with hierarchical clustering of average gene expression per scRNA-seq cluster. Color bars show normalized z-scores for each gene. **(E)** Visualization of *IL21R* expression in the UMAP and differential *IL21R* expression between BCL6^low^ and BCL6^high^ clusters. **(F)** *IL21R* expression in *IL21R*-positive cells (*IL21R* expression > 0) per cluster. **(G)** Pseudotime analysis using Monocle3 showing scRNA-seq UMAP colored by pseudotime and differential pseudotime values between BCL6^low^ and BCL6^high^ clusters. P-value was calculated using a Wilcoxon test. **(H)** Distribution of shared HIV-specific TCR clonotypes across BCL6^high^ clusters.

To focus on BCL6^high^ cells, we selected those with log-normalized *BCL6* expression > 2, which led to the identification of four BCL6^high^ clusters (Fig. S14A). Three of these clusters co-expressed PD-1 (BCL6^high^PD1^+^_1, BCL6^high^PD1^+^_2, BCL6^high^PD1^+^_3) and one was PD-1 negative (BCL6^high^PD1^−^) (Fig. 7A, B). Gene set enrichment analysis (GSEA) demonstrated transcriptional heterogeneity across BCL6^high^ subsets with differential enrichment of memory- and exhaustion-associated programs (Fig. 7C). Specifically, BCL6^high^PD1^−^ subsets showed greater relative enrichment for memory/stem-cell-memory signatures, whereas BCL6^high^PD1^+^ subsets – particularly BCL6^high^PD1^+^_3 – showed greater enrichment for exhaustion-associated and previously defined PD-1^high^ CD8^+^ T cell signatures^70^. In contrast, BCL6^high^PD1^−^ subset lacked enrichment for the PD-1^high^ signature, further validating our PD-1-based stratification.

Since BATF3 and BCL6 are classically associated with central memory and BATF3 with memory-associated differentiation programs in non-exhausted settings^32,34^, we benchmarked the BCL6^high^ subsets against T_cm_/naïve (central memory/naïve) cells. This revealed that the BCL6^high^PD1^−^ subset upregulated T_pex_ markers such as *TOX, SLAMF6, and TIGIT* alongside effector molecules (*NKG7, CCL4, GZMB, BHLHE40*, *TBX21, ZEB2*) (Fig. 7D, Fig. S14B, Fig. S15A). A similar profile was observed for the BCL6^high^PD1^+^_1 subset (Fig. 7D, Fig. S14B, Fig. S15B). Strikingly, the BCL6^high^PD1^+^_2 and BCL6^high^PD1^+^_3 subsets expressed high levels of exhaustion-associated transcripts (*NR4A1, NR4A2, NR4A3, HIF1A, ENTPD1, TOX, ZEB2, HAVCR2*) and proteins (CITE-seq CD39 and KLRG1), coupled with memory- and PD-1 maintenance associated TFs such as *FOXO1, FOXP1, ZEB1* and *BACH2*^63,71–76^ (Fig. 7D, Fig. S14B, Fig. S15C). However, relative to T_cm_/naïve cells, these subsets exhibited reduced “stemness” gene expression (e.g. *TCF7, BACH2, ID3, IL7R, CD28* and *CD27*) and increased expression of exhaustion-associated genes (*TOX, NR4A3, ZEB2, NFAT5, RUNX1)* (Fig. 7D, Fig. S14B, Fig. S15C). Thus, although they retain aspects of a memory-associated program, these subsets are transcriptionally distinct from conventional T_cm_/naïve cells.

In addition to memory-like features, BCL6^high^ clusters showed increased expression of IL-21 receptor (*IL-21R*) (Fig. 7D), compared to BCL6^low^ clusters (Fig. 7E). BCL6^high^ clusters not only demonstrated higher *IL21R* expression in *IL21R^+^* cells (*IL21R* expression > 0) (Fig. 7F), but also when including all cells (Fig. S16), suggesting a potentially enhanced capacity to respond IL-21. Notably, the BCL6^high^PD1^+^_3 cluster exhibited especially high expression of *IL-21R*, *STAT1/3/5* genes and downstream signaling genes (*JAK1/2, PIK3R1, BCL2L22, IRF4, MAF*) (Fig. 7D, F, Fig. S15C). To assess transcriptional relationships between BCL6^high^ subsets, we performed pseudotime analysis. BCL6^high^ populations occupied distinct regions of the inferred trajectory, with BCL6^high^PD1^−^ cells positioned centrally relative to BCL6^high^PD1^+^ subsets (Fig. 7G). The effector-like BCL6^high^PD1^+^_1 and more dysfunction-associated BCL6^high^PD1^+^_2/3 subsets displayed distinct transcriptional programs. These analyses are consistent with relationships among BCL6^high^ populations but do not establish lineage directionality.

Together, these data identify heterogeneous BCL6^high^ HIV-specific CD8^+^ T cell subsets, with BCL6^high^PD1^−^ cells showing relatively greater enrichment for memory-associated programs and BCL6^high^PD1^+^ subsets exhibiting effector-like or more dysfunction-associated features. Shared TCR clonotypes across clusters are consistent with relatedness among these populations but do not establish precursor-product relationships or lineage directionality.

### BATF3 associates with an IRF4/NAB1 transcriptional program linked to HIV-specific CD8^+^ T cell dysfunction

Given the differences in BATF3 expression and exhaustion-associated phenotypes between HIV-specific CD8^+^ T cells in ECs and CPs, we next sought to identify candidate transcriptional programs associated with BATF3 expression. Among candidate BATF3-associated genes identified through integrated multi-omic analysis (Fig. 2E, F), *IRF4* and *NAB1* were significantly elevated in CPs (Fig. 8A). Notably, *NAB1*, a known suppressor of the NFAT-driven activator EGR1^37–40^, was also among the top DEGs when comparing ECs to ART-treated CPs (Fig. 8B). To further support these candidate BATF3-associated genes, we overlaid footprint enrichment at BATF3-associated motifs and DARs from our *in vitro* ATAC-seq model (chronic vs acute stimulation) onto genes upregulated in CPs (Fig. 8C). This analysis identified *IRF4* and *NAB1* as candidate BATF3-associated genes associated with increased chromatin accessibility under chronic stimulation and elevated transcription in CPs (Fig. 8D). Pseudo-bulk analysis of BCL6^high^ HIV-specific cells from ART naïve CPs further corroborated higher *IRF4* and *NAB1* expression (Fig. 8E, F). Within the BCL6^high^ compartment, *NAB1* and *IRF4* remained enriched in CPs, while *EGR1* transcripts were markedly lower (Fig. 8G, H). This is consistent with a potential inverse relationship between *NAB1* and *EGR1* expression in these populations, while other EGR family members were not detectably expressed (Fig. S17A).

**Figure 8.**
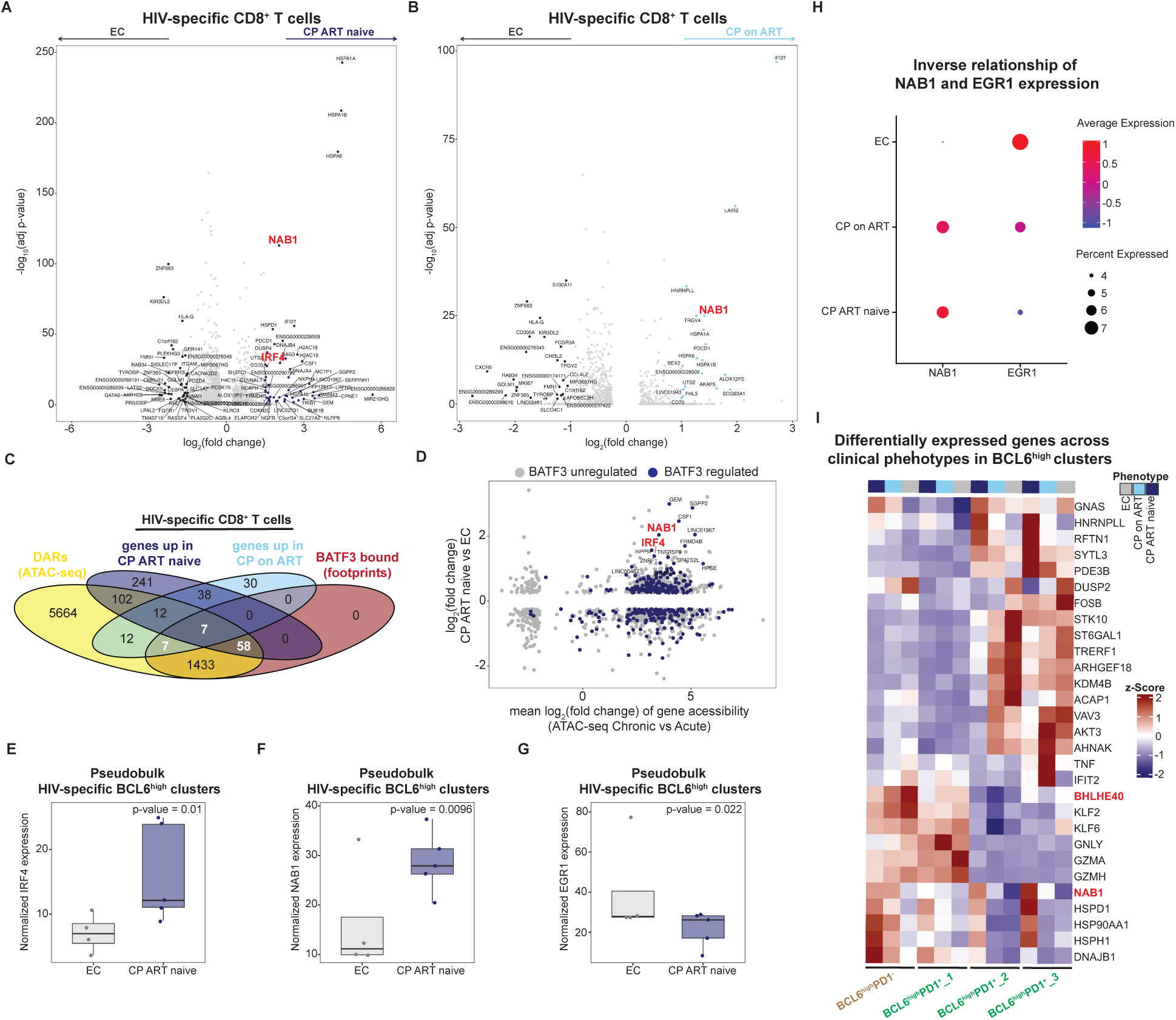
BATF3 associates with an IRF4/NAB1 transcriptional program during chronic HIV progression. (**A**) Differentially expressed genes in HIV-specific CD8^+^ T cells from ART naïve CPs vs ECs. (**B**) Differentially expressed genes in HIV-specific CD8^+^ T cells from CPs on ART vs ECs. (**C**) Integration of DARs from *in vitro* model (ATAC-seq chronic vs acute, Benjamini-Hochberg-adjusted P < 0.05) and footprints at BATF3-associated motifs (footprints in proximity to TSS in chronic) with genes upregulated in ART naïve CPs and CPs in ART. (**D**) Scatterplot of log_2_(fold change) in gene expression (DEGs, CPs ART naïve vs EC P < 0.05, absolute (log_2_(fold change) > 1) vs mean log_2_(fold change) in gene accessibility (ATAC-seq chronic vs acute, Benjamini-Hochberg-adjusted P < 0.05). BATF3 unsupported (grey) and BATF3-associated (blue, n=65). (**E**) *IRF4* expression calculated with DESeq2 pseudobulk analysis of HIV-specific BCL6^high^ from ECs (n=4) and ART naïve CPs (n=5). (**F**) *NAB1* expression calculated with DESeq2 pseudobulk analysis of HIV-specific BCL6^high^ from ECs (n=4) and ART naïve CPs (n=5). (G) *EGR1* expression calculated with DESeq2 pseudobulk analysis of HIV-specific BCL6^high^ from ECs (n=4) and ART naïve CPs (n=5). (**H**) *NAB1* and *EGR1* expression across clinical phenotypes in HIV-specific BCL6^high^ clusters. (**I**) Select differentially expressed genes from Fig. S18. Significantly differentially expressed genes comparing clinical phenotypes within each BCL6^high^ cluster are shown. Gene list was computed by performing pairwise differential gene expression analysis between clinical phenotypes within each cluster using only HIV-specific CD8^+^ T cells. Genes were filtered using an absolute(log_2_(Fold-change)) > 0.5 and adjusted p-value < 0.05. Average gene expression of resulting gene list was calculated across BCL6^high^ clusters of the entire dataset grouped by clinical phenotype.

Cluster-specific differential expression across viremic CPs, ART-treated CPs, and ECs revealed that viremic CPs are dominated by chronic-activation (*GNAS, HNRNPLL, RFTN1, SYTL3*, *PDE3B*) and stress-response programs (*HSPD1, HSP90AA1, HSPH1, DNAJB1*) with the highest *NAB1* levels in the BCL6^high^PD1^+^_3 cluster. ART-treated CPs retain partial activation (*TNF, IFIT2, VAV3, AKT3, AHNAK*) in the BCL6^high^PD1^+^_3 subset and cytotoxic potential in the BCL6^high^PD1^+^_1 cluster despite persistent BATF3-associated signaling, while ECs preserve stem-like (*NELL2*) and effector-competent profiles (*GZMA, GZMH*) with unique regulators such as *BHLHE40* (Fig. 8I, Fig. S17, Fig. S18). Collectively, these data define a candidate BATF3-associated IRF4/NAB1/EGR1 program linked to hyporesponsive features during chronic HIV progression and identify priorities for direct mechanistic testing.

## DISCUSSION

In states of persistent antigenic exposure, such as chronic viral infection and cancer, transcription factors that regulate human CD8^+^ T cell exhaustion have been incompletely defined. This is in part because *ex vivo* isolation of chronically stimulated antigen-specific CD8^+^ T cells from humans is often limited by low cell yields, constraining deep genomic profiling. In this study, we sought to overcome this obstacle by utilizing an *in vitro* chronic stimulation model^77^ that recapitulates several phenotypic and functional features of CD8^+^ T cell exhaustion. This enabled RNA-seq and ATAC-seq analyses at sufficient read depth to identify BCL6 and BATF3 as candidate factors associated with human CD8^+^ T cell dysfunction in this setting. However, repeated anti-CD3 stimulation may also induce sustained activation and cellular stress, potentially contributing to the hyporesponsive phenotype and the coexistence of memory- and exhaustion-associated markers observed in our model.

BCL6 and BATF3 have primarily been associated with memory formation^32,34^ and TCF-1 regulation^33^. A recent CRISPR screen of human CD8^+^ T cells demonstrated that BATF3 promoted specific features of memory T cells^36^, although utilized a limited readout of solely CCR7 expression. In our study overexpression of BATF3 or BCL6 in CD8^+^ T cells led to increased TCF-1 expression, predominantly within TOX^+^ cells, alongside reduced cytokine secretion upon stimulation, upregulated TIM-3 expression, and downregulated IL-7 receptor (CD127) expression. Notably, the substantial frequency of TIM-3^+^ cells in the activated eGFP control (∼48%; Fig. 3A) indicates that BATF3 and BCL6 further enhance TIM-3 expression above an already elevated activation-associated baseline. An alternative interpretation of these findings is that BATF3 and BCL6 promote or maintain aspects of a progenitor-exhausted (T_pex_) program rather than drive progressive dysfunction. The elevated *TCF7* expression and reduced viability observed under chronic stimulation are also compatible with preferential maintenance or survival of a TCF-1-expressing population. In addition, within the putative BATF3 regulatory network, we identified several exhaustion-associated candidate targets, which include NR4A family members, NFAT family members, *MYB, ZEB1*, IRF family and *ZBED2*. As our integrative analyses did not identify a robust BCL6 target gene set, the proposed downstream regulatory network is restricted to BATF3, and the molecular mechanisms underlying the observed effects of BCL6 remain unresolved.

In summary, these findings are consistent with context-dependent roles for BATF3 and BCL6, in which memory-associated transcriptional programs coexist with hyporesponsive features under chronic stimulation, underscoring the plasticity of human CD8^+^ T cell TF networks^18–20,22,23,26,49,54,56,61,78^.

While BATF3 has not previously been linked to CD8^+^ T cell dysfunction, its related family member BATF has been shown to modulate T cell states in chronic HIV infection^47^. In our model, both *BATF* and *BATF3* were upregulated upon initial stimulation, reflecting their established roles in CD8^+^ T cell activation^79,80^. However, under chronic stimulation conditions, *BATF* levels declined while *BATF3* expression continued to rise. Notably, in mice, BATF and BATF3 are functionally redundant^81^, whereas our data suggest divergent expression dynamics in human CD8^+^ T cells under chronic stimulation. However, given the similarity of DNA-binding motifs across bZIP/AP-1 family members, motif footprinting and activity analyses cannot distinguish BATF3-specific occupancy from that of related TFs. Together, these findings underscore the benefit of human-specific models of chronic CD8^+^ T cell stimulation to identify novel mediators, of which BATF3 and BCL6 have emerged as putative regulators.

We validated these findings *in vivo* by examining antigen-specific CD8^+^ T cells from individuals with advanced melanoma, chronic HCV infection and people living with HIV. In all three contexts, we observed subsets of CD8^+^ T cells with high BCL6 expression that co-expressed BATF3 and exhaustion-associated markers (TIM-3 and CD39), suggesting the possibility of common regulatory pathways for the two TFs. Melanoma-specific CD8^+^ T cells exhibited the phenotype most closely resembling that observed in our in vitro chronic stimulation model, supporting an association between BATF3 and BCL6 expression and exhaustion-associated CD8^+^ T cell phenotypes. In melanoma and HCV, chronically stimulated antigen-specific CD8^+^ T cells predominantly exhibited a BCL6^high^PD1^+^ phenotype. However, in the context of HIV, the BCL6^high^PD1^−^ subset was enriched in individuals on suppressive ART and in aviremic ECs. We suspect that this difference is due to the distinct antigenic milieu of HIV, which is characterized by low-level viral persistence rather than complete clearance (as was observed for HCV-infected individuals post-DAA). Differences in peripheral CD4 T cell counts, viremia, antigen distribution, and other disease-specific factors may all contribute to these cross-cohort phenotypic differences. Furthermore, CMV-specific CD8^+^ T cells can exhibit highly differentiated effector phenotypes, and differences in differentiation history may therefore contribute to the observed differences between antigen-specific populations^82^. Moreover, the relatively small clinical cohorts limit statistical power and warrant caution when interpreting differences between clinical groups.

Single-cell RNA-seq of HIV-specific CD8^+^ T cells further revealed that BCL6^high^PD1^+^ and BCL6^high^PD1^−^ cells are transcriptionally distinct. While BCL6^high^PD1^+^ cells display exhaustion-associated features, including higher expression of inhibitory receptors such as PD-1, TIM-3 and CD39, they concurrently retain memory-associated transcriptional programs. In contrast, BCL6^high^PD1^−^ cells exhibit relatively greater enrichment for memory-associated transcriptional programs^63,83^, despite also expressing select inhibitory receptors. The enrichment of memory-associated transcriptional programs in BCL6^high^PD1^−^ cells, elevated IL21R expression across BCL6^high^ populations, and the association of BCL6 expression with favorable clinical parameters are compatible with the maintenance of progenitor-like properties. Although these populations do not uniformly conform to canonical Tpex cells, the coexistence of memory-associated transcriptional features with non-canonical inhibitory receptor expression may reflect hybrid or uncoupled differentiation states without excluding a progenitor-like differentiation program. Together, these findings indicate that BCL6^high^ CD8^+^ T cells span states in which memory-associated and dysfunction-associated programs are simultaneously engaged, without establishing a uniform developmental ordering among these subsets. In the available functional assays, BCL6^high^ HIV-specific CD8^+^ T cell subsets showed reduced IFN-γ/TNF-α production and lower GZMB/PRF expression relative to BCL6^low^ subsets. Pseudotime and shared-clonotype analyses are consistent with transcriptional relationships among BCL6^high^ populations, but they do not establish precursor-product relationships or lineage directionality.

Despite their strong positive correlation in HIV-specific CD8^+^ T cells (Fig. 5D), BATF3 and BCL6 displayed divergent associations with clinical phenotypes. While BCL6 expression was associated with better-controlled HIV infection, elevated BATF3 expression distinguished BCL6^high^ HIV-specific CD8^+^ T cells in CPs from those in ECs. This distinction is consistent with our analysis of published TIL scATAC-seq data, in which BCL6 gene and motif activity peaked in early T_ex_ cells, whereas BATF3 activity peaked in terminal T_ex_ cells (Fig. S4A, B). These observations suggest that BCL6 and BATF3 may have distinct roles in the regulation of progenitor-associated and exhaustion-associated programs, respectively. Single-cell RNA-seq analysis revealed that CP-derived BCL6^high^ CD8^+^ T cells had significantly upregulated expression of *NAB1* and *IRF4*, which are both candidate BATF3-associated genes. In addition, the observed inverse relationship between *NAB1* and *EGR1* expression within our dataset was consistent with the known role of NAB1 to suppress EGR1^39^. Collectively, the observed expression pattern is consistent with a candidate BATF3-associated IRF4/NAB1/EGR1 program. However, the ChIP-seq evidence supporting the BATF3-IRF4 relationship derives from HTLV-1-transformed ATLL cell lines and may reflect a virus-driven regulatory network. Thus, the identified genes should be considered candidate BATF3-associated genes rather than validated direct targets in primary human CD8^+^ T cells. Furthermore, given the activation- and stress-associated transcriptional programs observed in CP-derived cells, the IRF4/NAB1/EGR1 expression pattern may also reflect sustained TCR stimulation rather than a BATF3-dependent program specific to CD8^+^ T cell dysfunction. EC-derived BCL6^high^ CD8^+^ T cells had lower BATF3 expression and displayed reduced expression of exhaustion-associated markers. In addition, we observed the unique expression of specific TFs in EC HIV-specific CD8^+^ T cells, such as *BHLHE40*, which have previously been shown to be a key regulator of T cell fitness and function^84^.

Together, our data support context-dependent, but potentially distinct, roles for BATF3 and BCL6 in human CD8^+^ T cell differentiation under chronic antigen exposure. While BCL6 appears more closely associated with progenitor- and memory-associated programs, BATF3 may contribute to exhaustion-associated transcriptional programs within these populations. Although overexpression of either factor reduces immediate cytokine output, cytokine production following PMA/ionomycin stimulation at day 7 post-transduction cannot distinguish progenitor-like differentiation from progressive dysfunction. We did not assess proliferative capacity, self-renewal, persistence or recall following antigen withdrawal in overexpressing cells, nor the developmental fate of BATF3-manipulated cells with respect to the Tpex compartment. Although our overexpression experiments demonstrate that BATF3 and BCL6 can modulate CD8^+^ T cell phenotypes, they do not establish whether endogenous expression of either factor is required for the development or maintenance of these states. Loss-of-function studies will be necessary to distinguish causal contributions from consequences of chronic stimulation and to assess their suitability as therapeutic targets. Thus, the respective contributions of BATF3 and BCL6 to progenitor maintenance versus progression toward terminal exhaustion remain to be established.

## MATERIAL AND METHODS

### Study design

The purpose of this study was to identify candidate transcriptional regulators associated with human CD8^+^ T cell differentiation under chronic stimulation and to characterize related phenotypes in *ex vivo* specimens from chronic infection and cancer. We used an *in vitro* model of persistent antigenic exposure to generate human CD8^+^ T cells with exhaustion-associated features and applied RNA-seq and ATAC-seq to nominate candidate transcriptional programs. We evaluated BATF3 and BCL6 by overexpression in primary human CD8^+^ T cells and by immunophenotyping antigen-specific CD8^+^ T cells from individuals with advanced melanoma, untreated HCV, and chronic HIV. Flow cytometry was the primary technique used to analyze these populations. ScRNA-seq of HIV-specific CD8^+^ T cells was used to characterize transcriptional heterogeneity and candidate BATF3-associated programs. Pseudotime and TCR-repertoire analyses were used to assess relationships among identified CD8^+^ T cell subsets.

### Cell culture

Primary human CD8^+^ T cells were cultured in RPMI supplemented with 10% FCS, 1x Pen-Strep, 1x Glutamax, 1x sodium pyruvate, 1x non-essential amino acids, 50μM β-mercaptoethanol, 100 units/ml IL-2, 10 units/ml IL-7 and 10 units/ml IL-15. HEK293T cells were cultured in DMEM supplemented with 10% FCS, 1xPenstrep, 1x Glutamax, 1x sodium pyruvate, 1x non-essential amino acids and 1x HEPES unless specified otherwise.

### Flow cytometry gating

Flow cytometry gating for all experiments involving flow cytometry can be found in Supplementary Figure 19.

### Melanoma human subjects

This study involves human participants and was approved by the Institutional Review Board (IRB) at Dana-Farber Cancer Institute for Banking protocol 05-042. All participants provided written informed consent for participation in the study prior to taking part. We collected blood from eleven treatment-naïve melanoma HLA-A201^+^ patients. PBMCs were extracted by Ficoll-Paque (GE Healthcare Life Sciences) density gradient centrifugation and frozen down for further processing.

### Human subjects living with HIV

HIV^+^ subjects were recruited from outpatient clinics at local Boston area clinics and from outside Boston. The Institutional Review Board of Massachusetts General Hospital approved the studies of cells derived from human blood samples. All human subjects gave written, informed consent. Peripheral blood mononuclear cells (PBMCs) from HIV^+^ individuals were collected by Ficoll gradient separation from ACD tubes or leukapheresis samples. They were then cryopreserved and stored in liquid nitrogen for future use. Controller status was classified as previously described (*86*). Progressor status was assigned to individuals with a viral load of 10,000 copies/mL or greater.

### HCV-infected human subjects

Patients with chronic genotype (GT) 1a HCV infection were enrolled in an open-label phase 3 clinical trial of paritaprevir/ritonavir, ombitasvir, dasabuvir and ribavirin designed to evaluate the effect of successful antiviral therapy on innate and adaptive immune responses (NCT02476617) (*87*). The clinical trial was approved by the Partners Healthcare Institutional Review Board and has been previously described (*9, 87*). All patients provided written informed consent. Patients were all chronically infected for 9 or more years with HCV GT 1a and presented no additional co-infections such as HIV or HBV. Trial participants were treated for 12 weeks with a combination of paritaprevir/ritonavir/ombitasvir + dasabuvir + ribavirin, and regular blood draws were collected before and after DAA therapy, including at least two leukapheresis collections at weeks 0 and 24. Additional leukaphereses were collected from four trial participants between weeks 60 and 80. PBMCs were extracted by Ficoll-Paque (GE Healthcare Life Sciences) density gradient centrifugation and frozen down for further processing.

### Acute and chronic stimulation of CD8^+^ T cells

Primary human CD8^+^ T cells were isolated from PBMCs of buffy coats from healthy donors by positive selection (Miltenyi). CD8^+^ T cells were stimulated at 1×10^6^/ml in CD8^+^ T cell culture media for 48h in tissue culture flasks previously coated with PBS containing 3μg/ml anti-CD28 and 5μg/ml anti-CD3. After the initial stimulation, activated CD8^+^ T cells were split into two conditions, acute and chronic. Cells in the chronic condition were placed into fresh media and restimulated every two days for two weeks (unless indicated otherwise) with plate-bound 3μg/ml anti-CD3. Cells in the acute condition were just placed in fresh media and not restimulated.

### Virus production

6×10^6^ HEK293T cells were plated in 15 ml of Optimem (Gibco) supplemented with 5% FCS, 1x Glutamax, 1x sodium pyruvate, 1x non-essential amino acids (transfection media) in a T75 flask. The next day the cells were transfected with 14μg of plasmid DNA, 10μg of psPAX and 4ug VSVG of using Lipofectamine 3000. 6h post transfection the media was refreshed and supplemented with 1x viral boost reagent (Alstem). The virus was harvested 24h and 48h post-transfection. Viral supernatants were spun at 500xg for 5min at 4°C and transferred to a new tube. 1x viral concentrator (Takara Bio) was added to the viral supernatant, mixed by inversion and incubated over night at 4°C. The following day the viral supernatant was spun at 1500xg for 45 min at 4°C. The supernatant was discarded, and the pellet resuspended using ice-cold Optimem medium (without supplements) at 100^th^ of the original viral supernatant volume. The concentrated virus was aliquoted and stored at −80°C.

### Ectopic overexpression

Primary human CD8^+^ T cells were isolated from PBMCs of buffy coats from healthy donors by positive selection (Miltenyi). CD8^+^ T cells were stimulated at 1×10^6^/ml in CD8^+^ T cell culture media for 48h in tissue culture flasks previously coated with PBS containing 3μg/ml anti-CD28 and 5μg/ml anti-CD3. After the initial stimulation, activated CD8^+^ T cells were resuspended in fresh CD8^+^ T cell media and infected with viruses delivering the constitutive lentiviral overexpression constructs encoding codon optimized BATF3 and BCL6 as well as eGFP in Table 2. The following day, infected CD8^+^ T cells were resuspended in fresh CD8^+^ T cell media. Infected CD8^+^ T cells were cultured for 7 days, with media changes every two days before phenotypic analysis.

Overexpression Plasmids

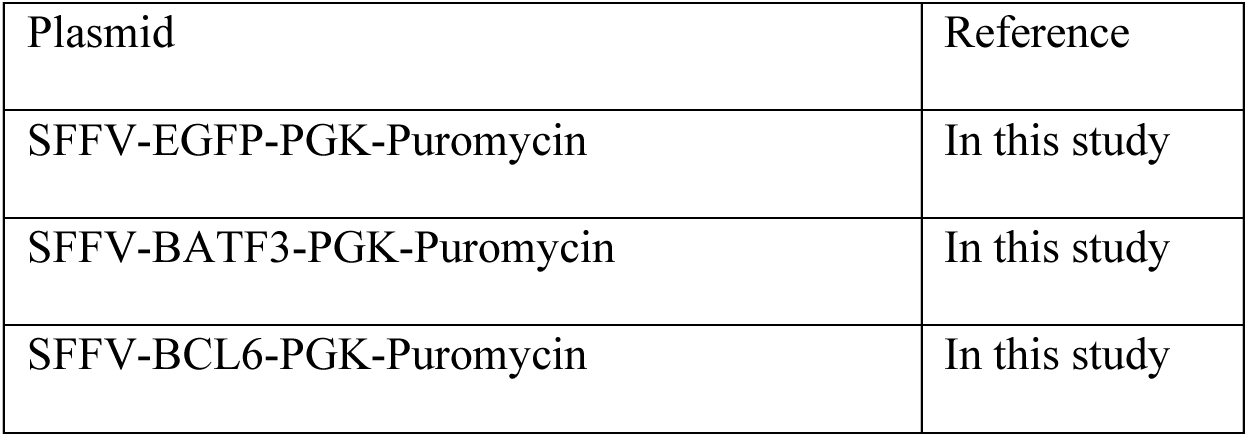

### Measurement of cytokine production of pan-CD8^+^ T cells

CD8^+^ T cells were restimulated with a cell activation cocktail containing brefeldin A (Biolegend) for 3 hours. Cells were stained with surface markers for 30 min at 4°C, washed twice and subsequently labeled with fixable Live/Dead blue viability dye for 20 min at 4°C. After two washes cells were fixed overnight using a FoxP3 Fixation/Permeabilization kit (eBioscence). Cells were washed twice and stained for 1h at room temperature for intracellular cytokines. Cells were washed twice and fixed in BD Cytofix fixation buffer for 30 min at 4°C, then washed and analyzed using a BD LSR Fortessa or BD A5 Symphony.

### Measurement of cytokine production of antigen-specific CD8^+^ T cells

PBMCs were thawed and CD8^+^ T cells were isolated by positive selection (Miltenyi). CD8 T cells were stimulated with APC-conjugated multimers (1:25 dilution) in CD8^+^ T cell media for 6 hours. After 1 hour of incubation a protein transport inhibitor cocktail (eBioscience) was added. Cells were stained with surface markers for 30 min at 4°C, washed twice and subsequently labeled with fixable Live/Dead blue viability dye for 20 min at 4°C. After two washes cells were fixed overnight using a FoxP3 Fixation/Permeabilization kit (eBioscence). Cells were then washed twice and stained for 1h at room temperature for intracellular cytokines. Cells were then washed twice and fixed in BD Cytofix fixation buffer for 30 min at 4°C. Cells were washed and analyzed using a BD LSR Fortessa or BD A5 Symphony.

### *Ex vivo* phenotyping of antigen-specific CD8^+^ T cells

PBMCs were thawed and CD8^+^ T cells were isolated by positive selection (Miltenyi). CD8^+^ T cells were stained with fluorochrome-conjugated or biotin-conjugated multimers (1:25 dilution) for 30 min at room temperature. Cells were washed twice and subsequently stained with surface markers and streptavidin for 30 min at 4°C. After 2 washes cells were labeled with fixable Live/Dead blue viability dye for 20 min at 4°C. After two washes, cells were fixed overnight using a FoxP3 Fixation/Permeabilization kit (eBioscence) and then washed twice before staining for 1h at room temperature for intracellular proteins. Cells were then washed twice and fixed in BD Cytofix fixation buffer for 30 min at 4°C, washed and analyzed using a BD LSR Fortessa, BD A5 Symphony or Cytek Aurora. To phenotype HCV-specific CD8^+^ T cells PBMCs were thawed and stained with APC-conjugated HCV-specific multimers and biotin-conjugated EBV- and CMV-specific multimers for 30 min at room temperature. Cells were washed twice and subsequently enriched for HCV-multimer+ cells by positive-magnetic bead selection for APC (Miltenyi). After enrichment cells were stained and analyzed as described above.

### Multimerization and fluorochrome labeling of HCV-specific monomers

Biotinylated HCV-specific monomers were stored at −80°C. To prepare for multimerization monomers were thawed on ice. A volume of APC-streptavidin (Thermo Fisher) at 0.1mg/ml equivalent to the monomer volume was added in 5 additions to the monomer with 10 min incubation in-between additions. APC-labeled multimers were stored at 4°C.

### Bulk RNAseq

CD8^+^ T cells were isolated from leukopaks (Miltenyi) of four donors (2 male and 2 female) by positive selection. RNA from one million cells was harvested (RNAeasy Qiagen) post-isolation, post activation and 8 days, 14 days and 21 days after acute and chronic stimulation with two technical replicates each. Total RNA was sequenced at 50 million reads per sample. Reads were aligned to the human genome using STAR. Differential gene expression analysis was performed using DESeq2 and ClusterProfiler was used for plotting GSEA using the gene set GSE9650.

### ATACseq

Primary human CD8^+^ T cells were isolated from PBMCs of two donors by positive selection (Miltenyi). 1×10^5^ CD8^+^ T cells were harvested post-isolation, post-activation and 14 days after acute or chronic stimulation with two technical replicates each. ATACseq was performed as previously described. Briefly, cells were collected and lysed. Nuclei were then isolated by centrifugation and washed. Nuclei were transposed with Tn5 transposase at 37C for 30 min. After DNA isolation and concentration, transposed DNA fragments were barcoded. ATACseq libraries were sequenced at a depth of 200 million read pairs per sample. FASTQ files were trimmed using TrimGalore and aligned to the human genome using bowtie2. MACS3 was used to call peaks for downstream analysis. TOBIAS and Homer were used for footprinting and motif analysis. ChIPseeker was used to annotate peaks, and differential accessibility analysis was performed using DESeq2. Tracks were visualized in IGV and Trackplot was used to plot tracks.

### RT-qPCR

RNA was isolated using the Qiagen RNAeasy kit. Reverse transcription was carried out by inputting an equal mass of RNA for each sample into a 20 μl SuperScript Vilo cDNA synthesis reaction. PCR reaction was performed with Perfecta SYBR Green Fastmix (Quanta BioSciences).

### scRNAseq

PBMCs were thawed and CD8^+^ T cells were isolated by positive selection (Miltenyi). CD8^+^ T cells were stained with fluorochrome and barcode-conjugated dextramers (1:25 dilution) for 20 min at room temperature. Cells were washed twice and subsequently stained with Total-SeqC (Hashtag and CITE-seq, BioLegend) and surface antibodies (fluorochrome-labeled anti-CD3) for 30 min at 4°C. After 2 washes cells were labeled with 7-AAD at 4°C. Live CD3^+^ multimer^+^ cells were sorted using BD FACSAria. scRNA-seq libraries were prepared using the 10x Genomics Chromium 5’ scRNA-seq workflow and sequenced using Illumina NovaSeq. scRNA-seq were generated using the 10x Cell Ranger Multi pipeline (v8.0.1) and GRCh38 genome. Downstream analyses were performed in R (version 4.4.1) and Seurat (version 5.1). Cells with less than 200 features, more than 3000 features, more than 10% mitochondrial reads and more than 40% ribosomal reads were excluded. Standard Seurat data processing was performed NormalizeData, FindVariableFeatures, ScaleData, RunPCA, FindNeighbors and FindClusters. Harmony was used to integrate the data and remove batch effects. The final resolution on clusters was 1. DEGs were calculated using the functions FindAllMarkers or FindMarkers (Seurat) for pairwise comparisons using a log2 fold-change threshold of 0.125, a minimum fraction (min.pct) of 0.1, and an adjusted *P* value of less than 0.05, and included the number of counts as a latent variable. Average gene expression was calculated using the AverageExpression function (Seurat). GO pathways analysis was performed using EnrichGO. All heatmaps were generated using ComplexHeatmap (version 2.20).

Pseudotime analysis was performed using Monocle3. Paired V(D)J sequencing data were processed from filtered contig annotations; productive TRA and TRB chains were assigned to scRNA-seq cell barcodes and analyzed using scRepertoire to quantify clonotype sharing across clusters. These analyses were used to assess relationships among populations and were not interpreted as evidence of lineage directionality.

## Acknowledgements

We thank all donors of the study and members of the laboratories of B.D.W. and G.D.G. We thank E. John Wherry (UPenn) for helpful advice on the manuscript. We also thank Sophia Liu (Ragon Institute) for guidance on scRNA-seq analysis. This work was supported by funds from the Ragon Institute of Mass General Brigham, MIT and Harvard and Burroughs Wellcome Career Award for Medical Scientists. G.D.G. is also supported by the Gates Foundation, Howard Goodman Fellowship, and Giammaria and Sabrian Giuliani MGB Research Scholar Award.

## Author contributions

Conceptualization: A.K.T., G.D.G.

Methodology: A.K.T., S.A.V., G.D.G.

Investigation: A.K.T., S.B., A.S.S.

Analysis: A.K.T.

Funding Acquisition: G.D.G.

Provided Clinical Specimens: G.M.G., J.B., D.L, F.S.H M.P.M.

Supervision: A.K.T., B.D.W., G.D.G.

Writing – original draft: A.K.T., G.D.G.

Writing – review & editing: A.K.T., G.M.G., S.A.V., B.D.W., G.D.G.

## Competing interests

The authors declare no competing interests.

## Notes

### Competing Interest Statement

The authors have declared no competing interest.

