## Supplementary Figures for "BATF3 and BCL6 are associated with CD8+ T cell hyporesponsiveness in chronic infection and cancer"

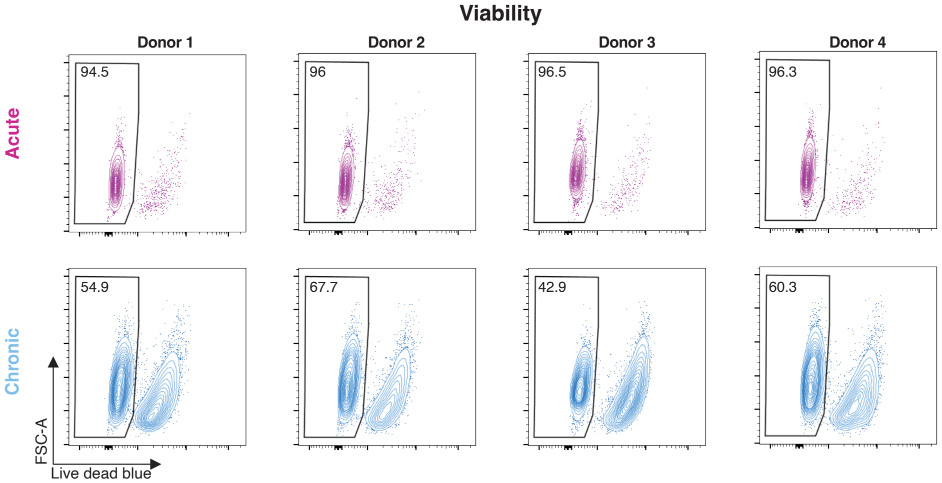


**Supplementary Figure 1**. **Chronic stimulation of human $CD8^+$ T cells *in vitro* leads to reduced cell fitness.**
Flow cytometry plots showing frequency of viable cells in acutely and chronically stimulated $CD8^+$ T cells 14 days post activation across all four donors.

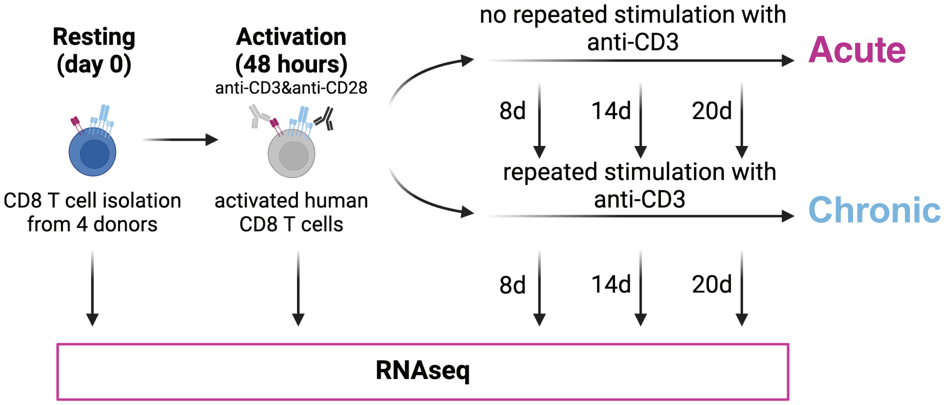


**Supplementary Figure 2. Illustration of the bulk RNA-seq approach using an *in vitro* chronic stimulation model of human $CD8^+$ T cells.**

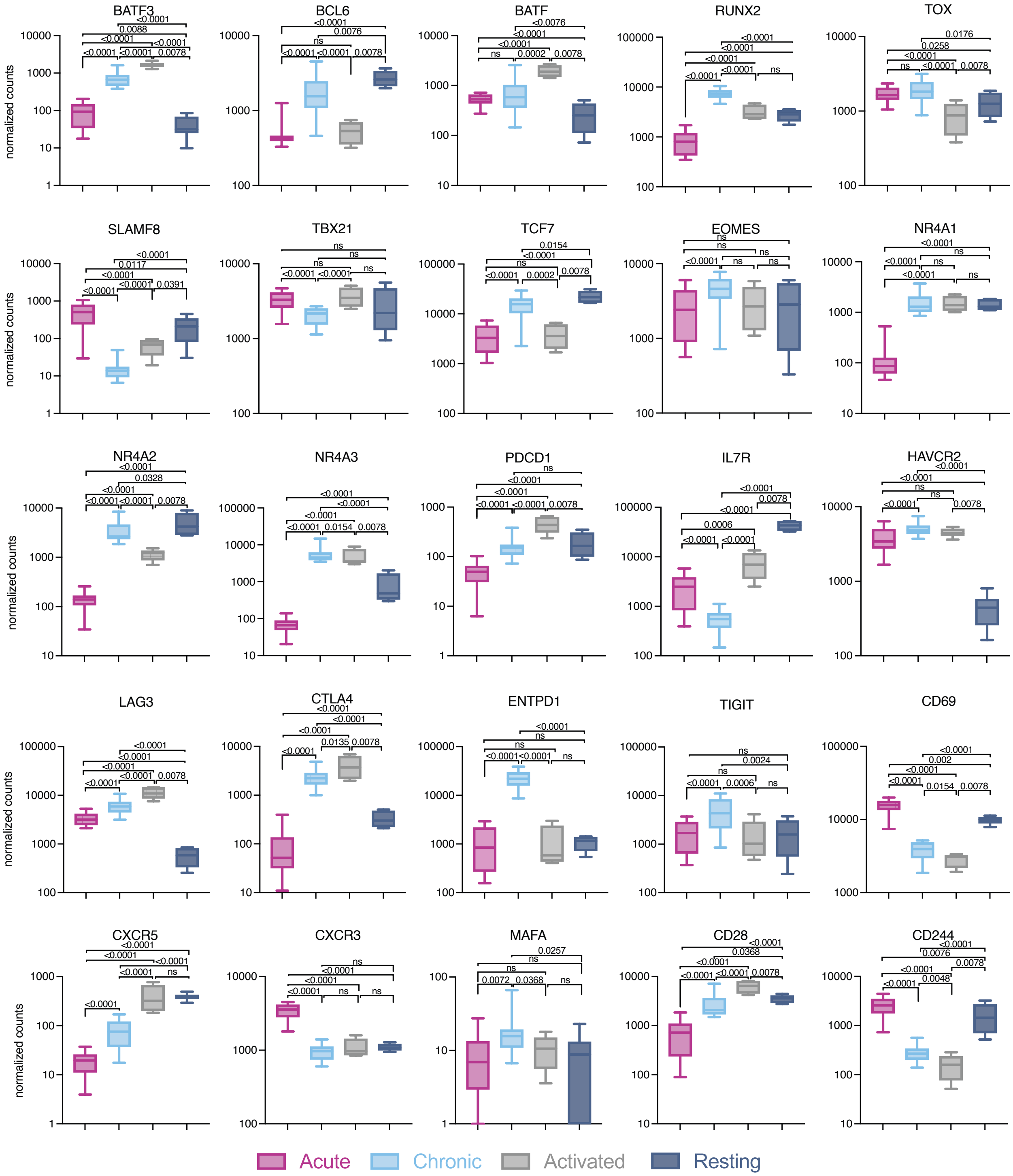



**Supplementary Figure 3. Bulk RNA-seq reveals gene expression changes in chronically stimulated human $CD8^+$ T cells.** Normalized counts are shown in resting, activated, acutely, and chronically stimulated $CD8^+$ T cells for selected genes. Normalized counts were calculated with DESeq2. *P* values for acute vs. chronic and resting vs. activated were calculated with a Wilcoxon matched-pair signed rank test. *P* values for acute vs. resting, acute vs. activated, chronic vs. resting and chronic vs. activated were calculated with a Mann-Whitney test.

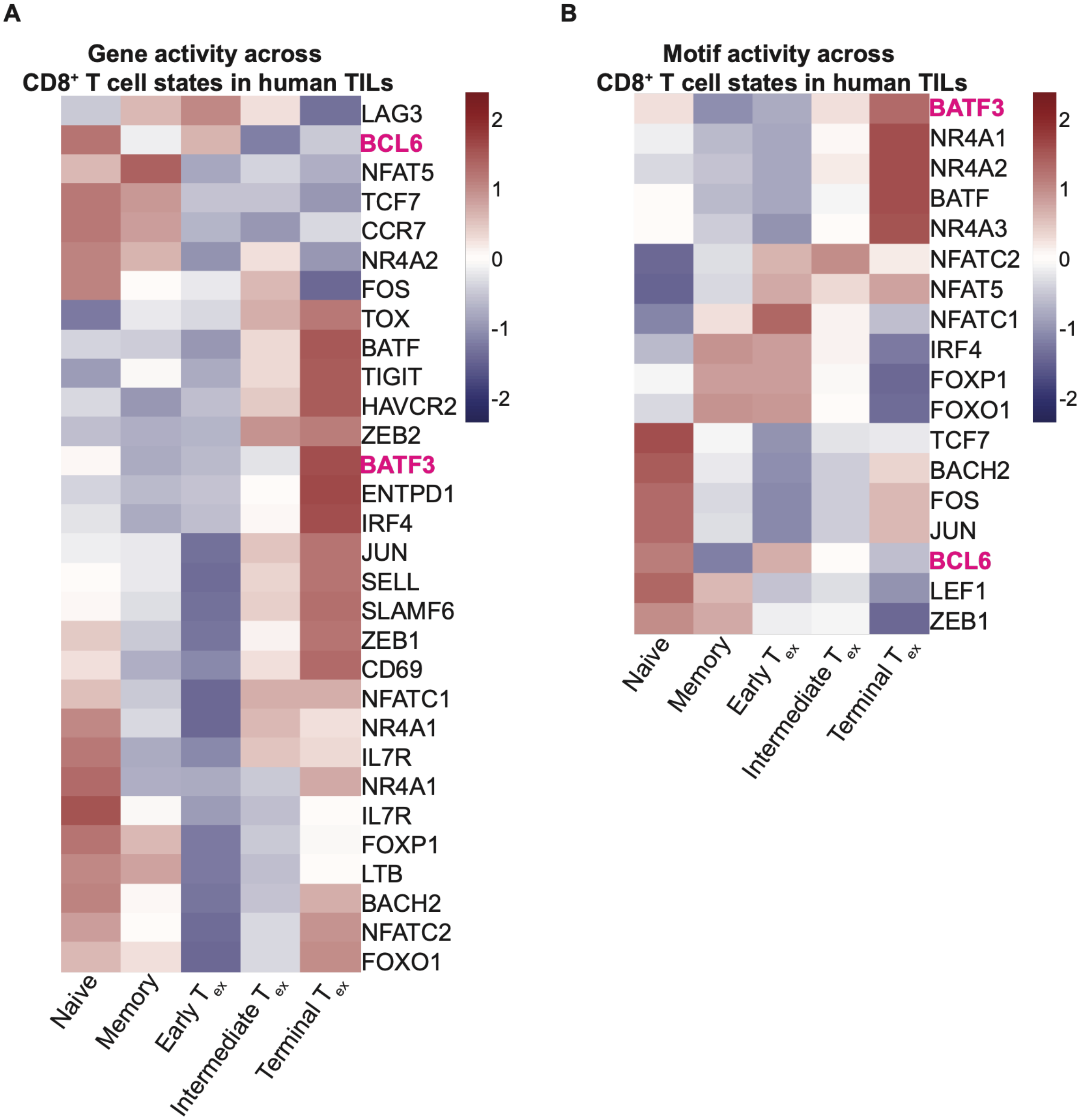


**Supplementary Figure 4. BATF3 gene and motif activity are enriched in terminally exhausted human tumor-infiltrating $CD8^+$ T cells.** (**A**) Heatmap of gene activity scores for selected TFs and genes associated with memory, activation and chronic stimulation across human tumor infiltrating $CD8^+$ T cell states identified in a published single-cell ATAC-seq dataset[62]. (**B**) Heatmap of motif activity scores for selected TFs associated with memory, activation and chronic stimulation across human tumor infilatrating $CD8^+$ T cell states identified in a published single-cell ATAC-seq dataset[62].

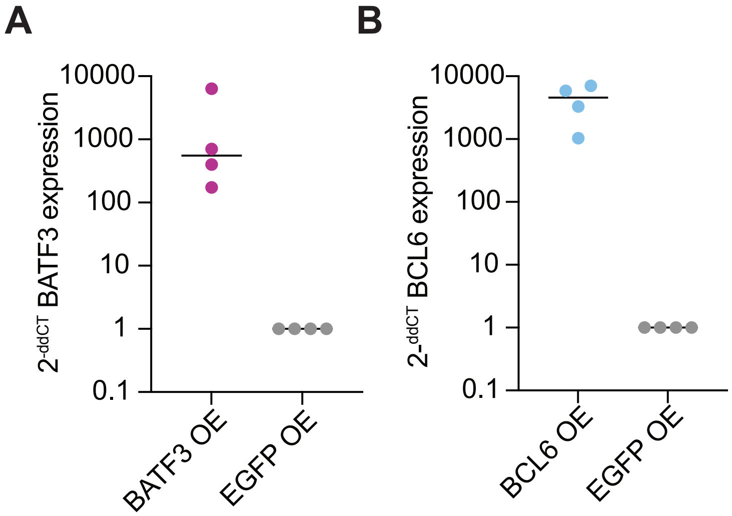


**Supplementary Figure 5**. **Ectopic overexpression of BATF3 and BCL6 increases their transcript levels in $CD8^+$ T cells**. (**A**) Average *BATF3* expression on day 7 post-transduction. Change in *BATF3* expression was calculated using the $2^{-ddCT}$ method relative to *BATF3* expression levels in the eGFP overexpression (OE) condition and relative to the housekeeping gene *GAPDH*. **(B)** Average *BCL6* expression on day 7 post-transduction. Change in *BCL6* expression was calculated using the $2^{-ddCT}$ method relative to *BCL6* expression levels in the eGFP overexpression (OE) condition and relative to the housekeeping gene *GAPDH*.

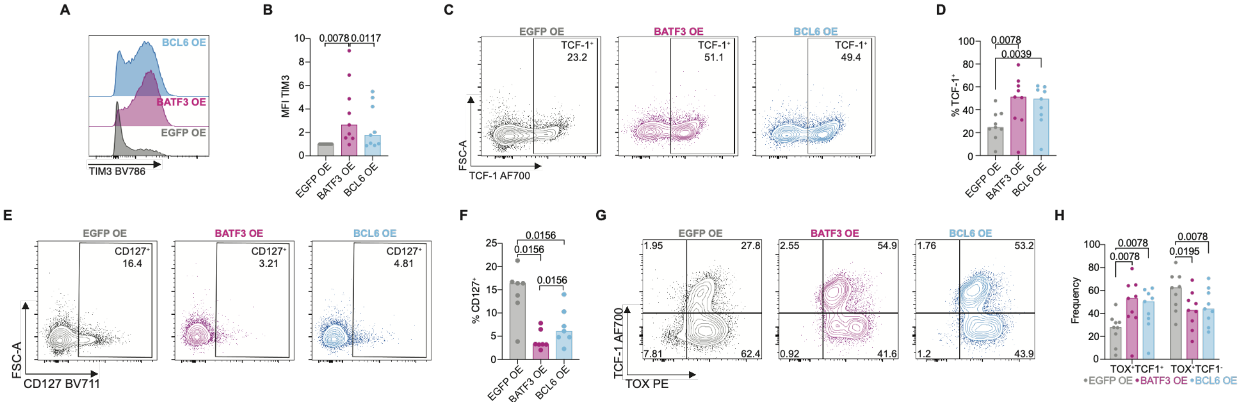


**Supplementary Figure 6**. **Overexpression of BATF3 or BCL6 increases TIM-3 and alters TCF-1 expression.** (**A**) Representative TIM-3 expression in $CD8^+$ T cells overexpressing eGFP, BATF3, or BCL6 7 days post-transduction. (**B**) Fold-change of median fluorescence intensity (MFI) of TIM-3 on eGFP, BATF3, and BCL6 overexpressing (OE) $CD8^+$ T cells from human donors 7 days post-transduction (n=9). (**C**) Representative TCF-1 expression in eGFP, BATF3, and BCL6 overexpressing (OE) $CD8^+$ T cells from human donors 7 days post-transduction. (**D**) Frequency of $TCF-1^+$ human $CD8^+$ T cells upon eGFP, BATF3, and BCL6 overexpression 7 days post-transduction (n=9). (**E**) Representative CD127 expression in eGFP, BATF3, and BCL6 overexpressing (OE) $CD8^+$ T cells from human donors 7 days post-transduction**.** (**F**) Frequency of $CD127^+$ human $CD8^+$ T cells upon eGFP, BATF3, and BCL6 overexpression 7 days post-transduction (n=7). (**G**) Representative gating of TCF-1 and TOX expression in eGFP, BATF3 and BCL6 overexpressing (OE) $CD8^+$ T cells 7 days post-transduction. (**H**) Percent frequency of $TOX^+TCF-1^+$ and $TOX^+TCF-1^-$ $CD8^+$ T cells from human donors 7 days post-transduction (n=9). P values were calculated with Wilcoxon matched-pair signed rank test.

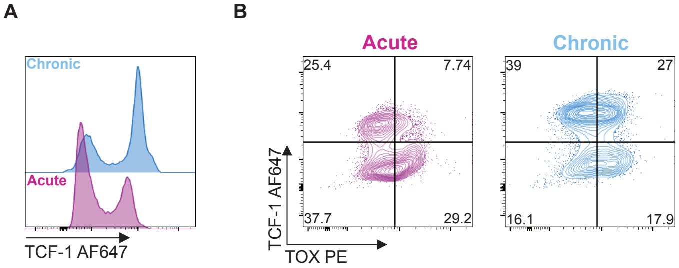


**Supplementary Figure 7. Chronic stimulation of human $CD8^+$ T cells *in vitro* induces TCF-1 expression.** (**A**) Representative TCF-1 expression in acutely and chronically stimulated human $CD8^+$ T cells 14 days post activation. (**B**) Representative gating of TCF-1 and TOX expression in acutely and chronically stimulated human $CD8^+$ T cells 14 days post activation.

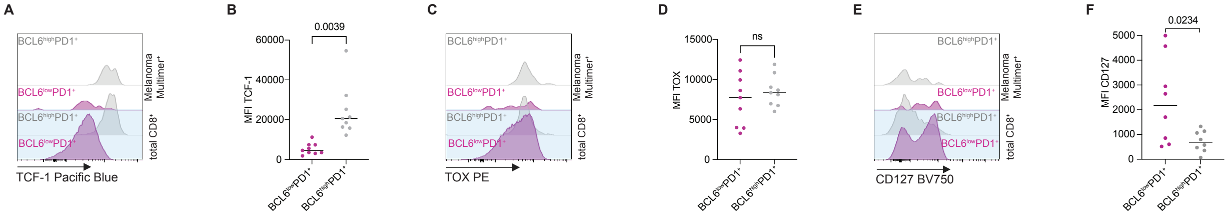


**Supplementary Figure 8. $BCL6^{high}BATF3^{high}PD1^+$ melanoma-specific $CD8^+$ T cells exhibit exhaustion-associated phenotypic features.** **(A)** Representative TCF-1 expression in $BCL6^{low}PD1^+$ and $BCL6^{high}PD1^+$ melanoma-specific $CD8^+$ T cells compared to total $CD8^+$ T cells. (**B**) MFI of TCF-1 in $BCL6^{low}PD1^+$ and $BCL6^{high}PD1^+$ melanoma-specific $CD8^+$ T cells (n=9). (**C**) Representative TOX expression in $BCL6^{low}PD1^+$ and $BCL6^{high}PD1^+$ melanoma-specific $CD8^+$ T cells compared to total $CD8^+$ T cells. (**D**) MFI of TOX in $BCL6^{low}PD1^+$ and $BCL6^{high}PD1^+$ melanoma-specific $CD8^+$ T cells (n=9). (**E**) Representative CD127 expression in $BCL6^{low}PD1^+$ and $BCL6^{high}PD1^+$ melanoma-specific $CD8^+$ T cells compared to total $CD8^+$ T cells. (**F**) MFI of CD127 in $BCL6^{low}PD1^+$ and $BCL6^{high}PD1^+$ melanoma-specific $CD8^+$ T cells (n=9). P values were calculated with a Wilcoxon matched-pair signed rank test.

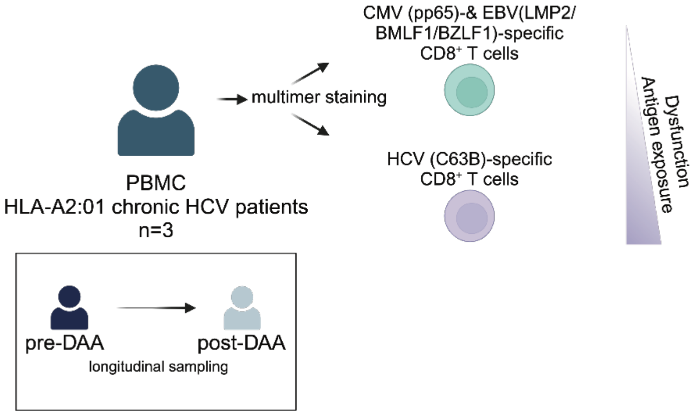



**Supplementary Figure 9. Graphical overview of experimental design for flow cytometry profiling of $CD8^+$ T cells from Hepatitis C virus-infected individuals.** Graphical overview and experimental design of flow cytometry profiling approach of CMV&EBV-specific and non-escaped HCV-specific $CD8^+$ T cells in a study cohort of HLA-A*02:01 chronically HCV-infected individuals with longitudinal samples of the viremic (pre-DAA) and aviremic (post-DAA) state (n=3).

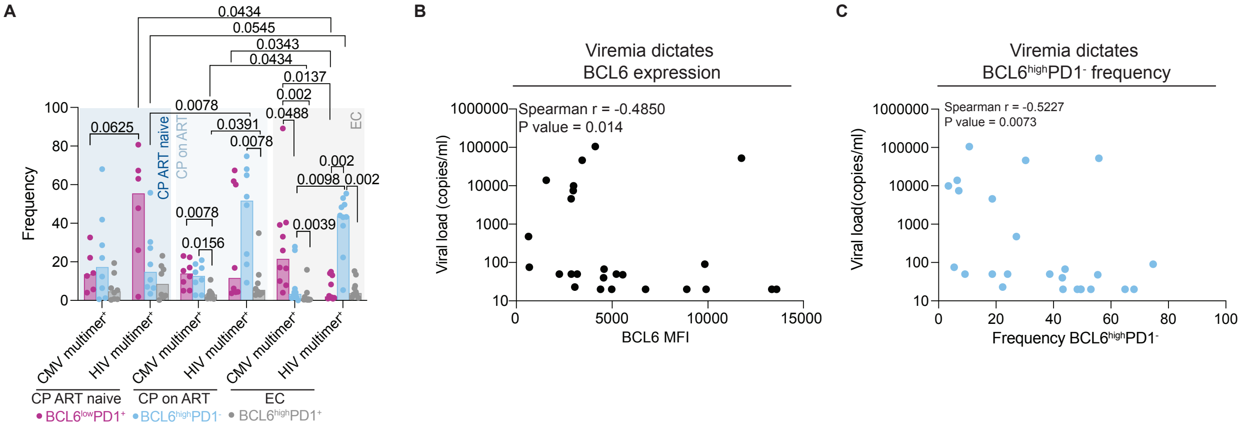



**Supplementary Figure 10. Viral suppression correlates with high BCL6 expression and high frequencies of BCL6$^{high}$PD1$^-$ HIV-specific CD8$^+$ T cells in PLWH.** (**A**) Frequencies of BCL6$^{low}$ and BCL6$^{high}$ subsets in CMV and HIV-specific CD8$^+$ T cells across different clinical phenotypes of PLWH (CP ART naïve n=6, CP on ART n=8, EC n=10). (**B**) Correlation of viral load with BCL6 expression (n=24). (**C**) Correlation of viral load and BCL6$^{high}$PD1$^-$ HIV multimer$^+$ CD8$^+$ T cells frequency in PLWH (n=24).

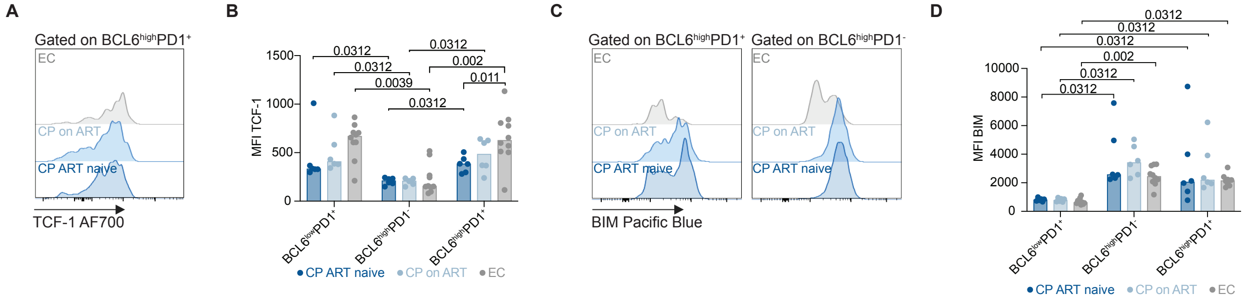



**Supplementary Figure 11. $BCL6^{high}$ $CD8^+$ T cells exhibit distinct TCF-1 and BIM expression in PLWH.** (**A**) Representative TCF-1 expression in HIV $multimer^+$ $BCL6^{high}PD1^+$ $CD8^+$T cells of a CP ART naïve and on ART individual as well as an EC individual. (**B**) TCF-1 MFI in HIV $multimer^+$ $BCL6^{low}PD1^+$, $BCL6^{high}PD1^-$ and $BCL6^{high}PD1^+$ in CP ART naïve (n=6), CP on ART (n=6) and EC (n=10). (**C**) Representative BIM expression in HIV $multimer^+$ $BCL6^{high}PD1^+$ and $BCL6^{high}PD1^-$ $CD8^+$T cells of a CP ART naïve and on ART individual as well as an EC individual. (**D**) BIM MFI in HIV $multimer^+$ $BCL6^{low}PD1^+$, $BCL6^{high}PD1^-$ and $BCL6^{high}PD1^+$ in CP ART naïve (n=6), CP on ART (n=6) and EC (n=10).

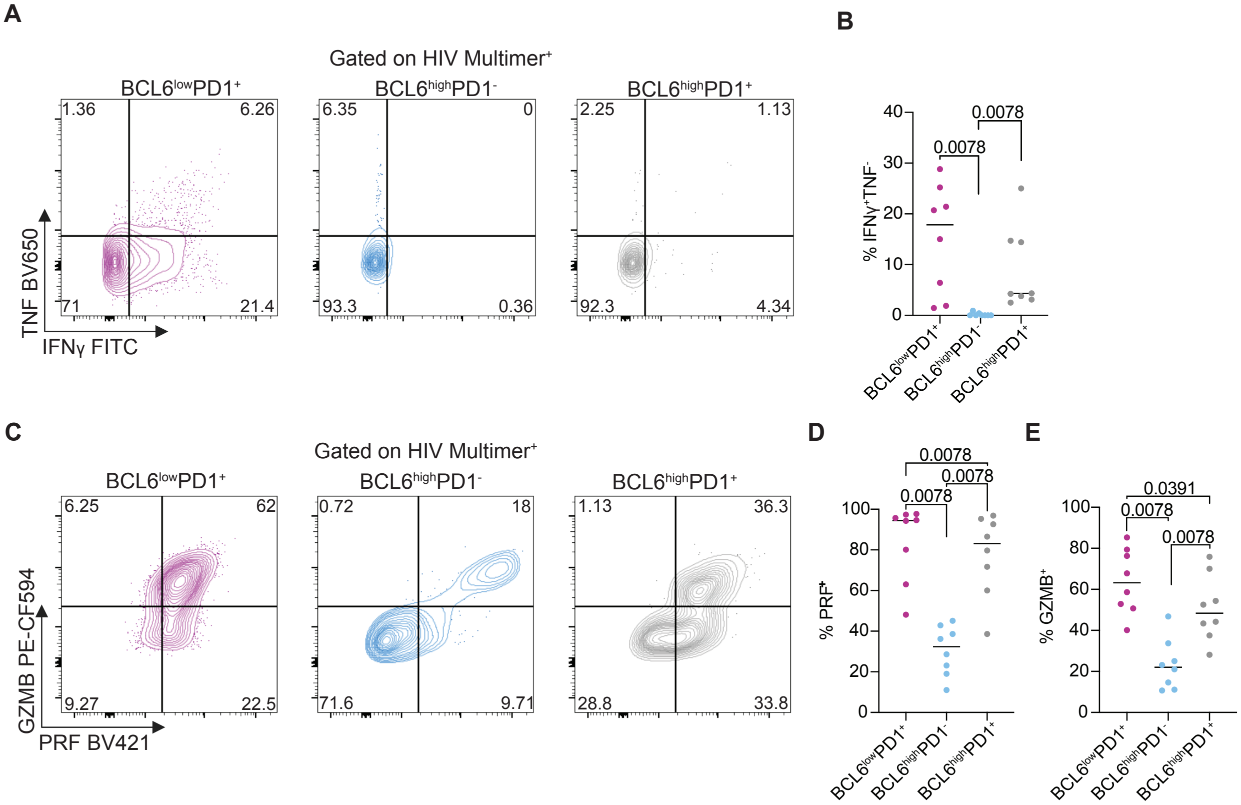


**Supplementary Figure 12. BCL6$^{high}$ CD8$^{+}$ T cells in PLWH show compromised effector function.** (**A**) Representative gating of IFNγ and TNF expression in HIV multimer$^{+}$ BCL6$^{low}$PD1$^{+}$, BCL6$^{high}$PD1$^{-}$ and BCL6$^{high}$PD1$^{+}$ CD8$^{+}$ T cells post *ex vivo* multimer stimulation (n=8). (**B**) Frequency of IFNγ$^{+}$TNF$^{-}$ in HIV multimer$^{+}$ BCL6$^{low}$PD1$^{+}$, BCL6$^{high}$PD1$^{-}$ and BCL6$^{high}$PD1$^{+}$ CD8$^{+}$ T cells post *ex vivo* multimer stimulation (n=8). (**C**) Representative gating of GZMB and PRF expression in HIV multimer$^{+}$ BCL6$^{low}$PD1$^{+}$, BCL6$^{high}$PD1$^{-}$ and BCL6$^{high}$PD1$^{+}$ CD8$^{+}$ T cells post *ex vivo* multimer stimulation. (**D**) Frequency of PRF$^{+}$ cells in HIV multimer$^{+}$ BCL6$^{low}$PD1$^{+}$, BCL6$^{high}$PD1$^{-}$ and BCL6$^{high}$PD1$^{+}$ CD8$^{+}$ T cells post *ex vivo* multimer stimulation (n=8). (**E**) Frequency of GZMB$^{+}$ cells in HIV multimer$^{+}$ BCL6$^{low}$PD1$^{+}$, BCL6$^{high}$PD1$^{-}$ and BCL6$^{high}$PD1$^{+}$ CD8$^{+}$ T cells post *ex vivo* multimer stimulation (n=8). *P* values were calculated using a Wilcoxon matched-pair signed rank test.

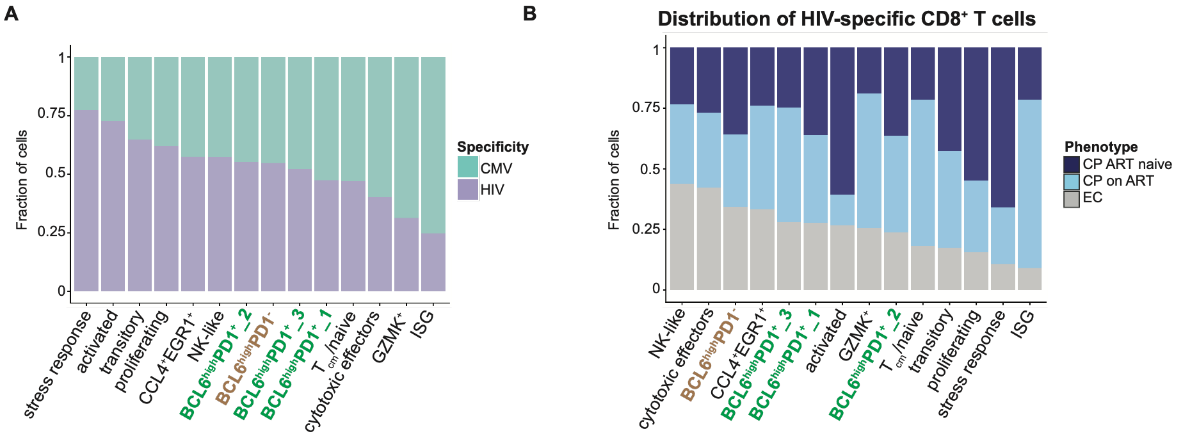


**Supplementary Figure 13. Sample-normalized scRNAseq cluster composition.** (**A**) Cluster proportions of CMV- and HIV-specific $CD8^+$ T cells per cluster. (**B**) Cluster proportions of HIV-specific $CD8^+$ T cells across individual clinical phenotypes per cluster.

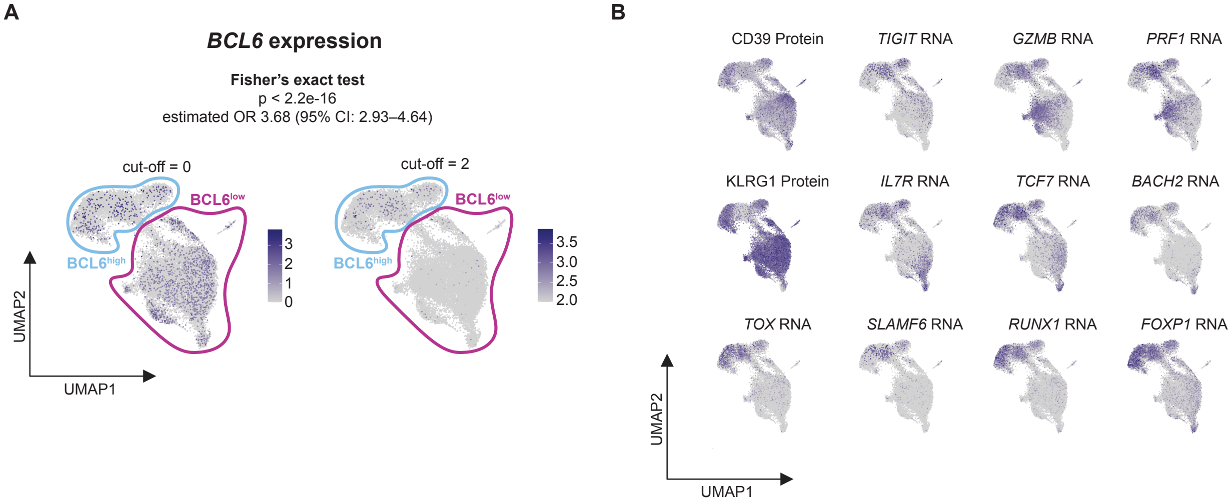



**Supplementary Figure 14. $BCL6^{high}$ $CD8^+$ T cell clusters exhibit distinct transcriptional profiles.** (**A**) Identification of $BCL6^{high}$ and $BCL6^{low}$ clusters in UMAP. UMAP shows *BCL6* expressing cells without (cut-off = 0) and with (cut-off = 2) cut-off. Log-normalized RNA expression cut-offs were set for $BCL6^{low} < 2$ and $BCL6^{high} > 2$. *P* value and odds ratio (OR) were calculated with a Fisher’s exact test to determine significant enrichment of $BCL6^{high}$ cells in $BCL6^{high}$ clusters over $BCL6^{low}$. (**B**) UMAP plots showing cells with high expression of CD39 and KLRG1 protein as well as *TIGIT, GZMB, PRF1, IL7R, TCF7, BACH2, TOX, SLAMF6, RUNX1* and *FOXP1* transcripts.

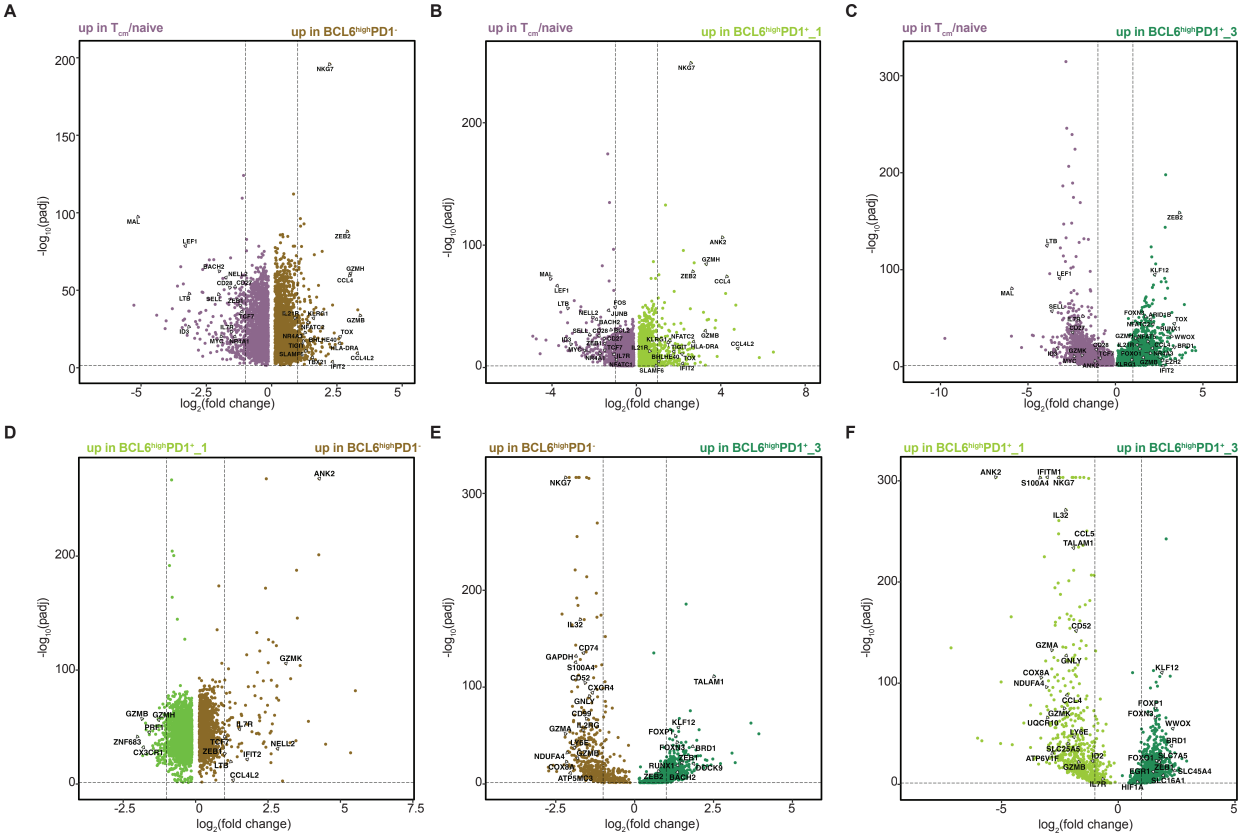


**Supplementary Figure 15. scRNA-seq reveals the heterogeneity of HIV-specific $BCL6^{high}$ $CD8^+$ T cells with distinct gene expression profiles.** (**A-C**) Significant (p value $< 0.05$) differentially expressed genes between $BCL6^{high}$ and $T_{cm}$ clusters. (**D-F**) Significant (p value $< 0.05$) differentially expressed genes between $BCL6^{high}$ clusters. (**A**) Differential gene expression analysis between $BCL6^{high}PD1^-$ and $T_{cm}$/naïve. (**B**) Differential gene expression analysis between $BCL6^{high}PD1^+$_1 and $T_{cm}$/naïve. (**C**) Differential gene expression analysis between $BCL6^{high}PD1^+$_3 and $T_{cm}$/naïve. (**D**) Differential gene expression analysis between $BCL6^{high}PD1^-$ and $BCL6^{high}PD1^+$_3. (**E**) Differential gene expression analysis between $BCL6^{high}PD1^+$_1 and $BCL6^{high}PD1^-$. (**F**) Differential gene expression analysis between $BCL6^{high}PD1^+$_1 and $BCL6^{high}PD1^+$_3.

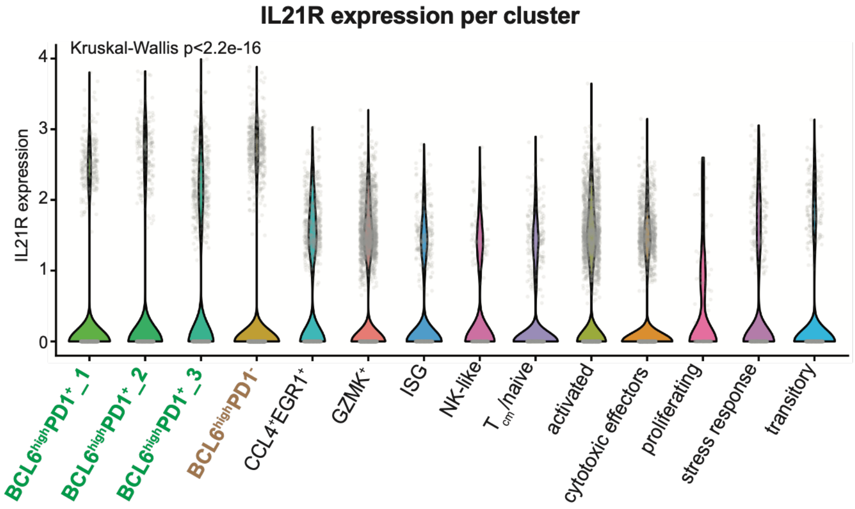


**Supplementary Figure 16. *IL21R* expression per cluster.** *IL21R* expression is shown across all antigen-specific $CD8^{+}$ T cell clusters, including *IL21R*-negative and *IL21R*-positive cells. P value was calculated using a Kruskal-Wallis test.

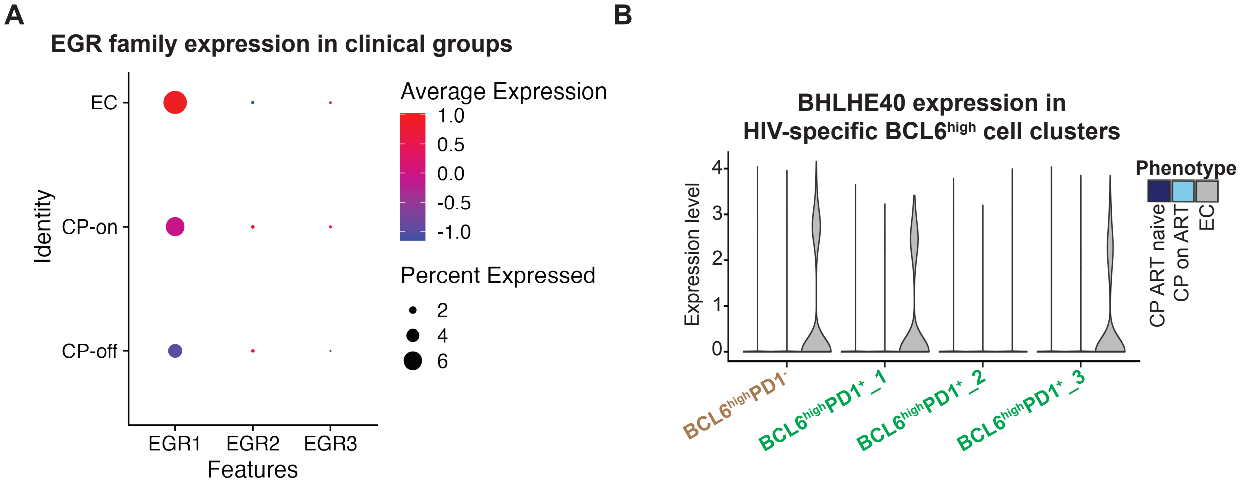



**Supplementary Figure 17. *EGR1* and *BHLHE40* are associated with natural HIV control.** (**A**) Expression of EGR family TFs across clinical groups in $BCL6^{high}$ HIV-specific $CD8^{+}$ T cells. (**B**) *BHLHE40* expression across $BCL6^{high}$ clusters from different clinical groups.

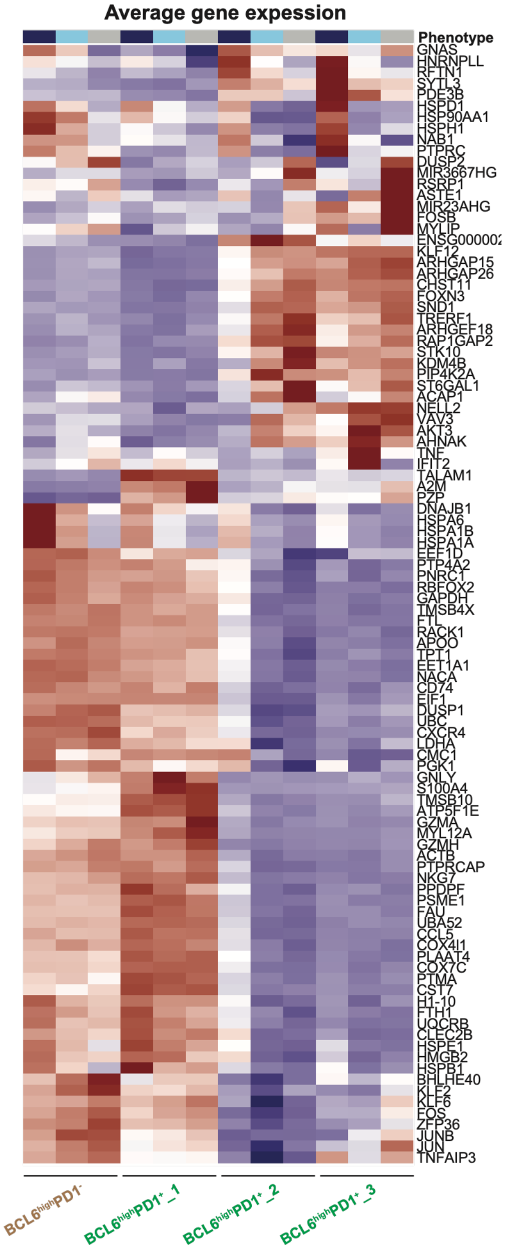


**Supplementary Figure 18. $BCL6^{high}$ subsets exhibit distinct transcriptional profiles in elite controllers and chronic progressors.** Significantly differentially expressed genes comparing clinical phenotypes within each $BCL6^{high}$ cluster are shown. Gene list was computed by performing pairwise differential gene expression analysis between clinical phenotypes within each cluster using HIV-specific cells only. Genes were filtered using an absolute($\log_2$(Fold-change)) $> 0.5$ and adjusted p-value $< 0.05$. Average gene expression of resulting gene list was calculated across $BCL6^{high}$ clusters of the entire dataset grouped by clinical phenotype.

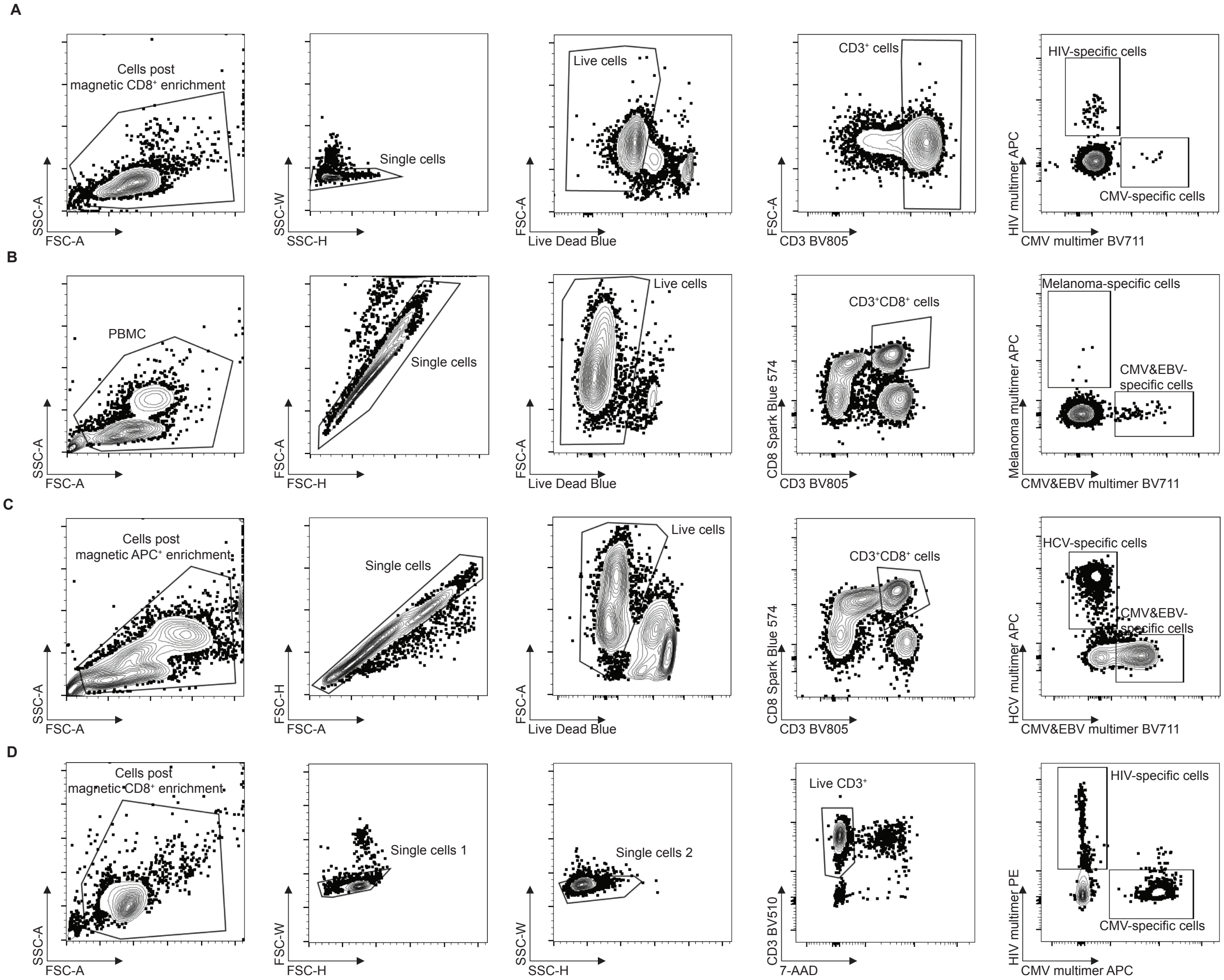


**Supplementary Figure 19. Flow cytometry gating.** (**A**) Gating on HIV- and CMV-specific $CD8^+$ T cells in $HIV^+$ individuals. (**B**) Gating on melanoma- and CMV&EBV-specific $CD8^+$ T cells in PBMCs of melanoma patients. (**C**) Gating on HCV- and CMV&EBV-specific $CD8^+$ T cells in HCV-infected individuals. (**D**) Gating for cell sorting of HIV- and CMV-specific $CD8^+$ T cells for scRNA-seq experiment.
